# Astrocytic mGluR5-Signaling Regulates Synaptic Dynamics in Cocaine Seeking

**DOI:** 10.64898/2026.12.04.771403

**Authors:** Alexander K. Zinsmaier, Shi Yan, Junshi Wang, Wanqiu Chen, Zhong Chen, Anagha Kangovi, Zheng Xu, Min Li, Linjie Jin, Xiguang Qi, Paloma-Renata H. Rodriguez, Qize Li, Charles Wang, Eric J. Nestler, Oliver M. Schlüter, Yan Dong

## Abstract

**Background:** Astrocytic mGluR5 is abundant during brain development but declines to low levels in adulthood, and it has therefore been viewed as a developmental receptor. However, emerging evidence implicates astrocytic mGluR5 in regulation of synaptic function and other cellular processes. Given the critical role of mGluR5 in synaptic and behavioral alterations associated to substance use disorders, we ask whether adult astrocytes engage mGluR5 signaling in response to cocaine, and whether the astrocytic mGluR5 signaling shapes the circuit remodeling that underlies cocaine seeking.

**Methods:** Using single-nucleus RNA sequencing (snRNA-seq), astrocyte-specific viral mGluR5 knockdown, GCaMP6f Ca²⁺ imaging, whole-cell electrophysiology, and operant cocaine self-administration, we characterize astrocytic mGluR5 in the NAcSh and test its contribution to cocaine-induced circuit remodeling and subsequent drug seeking.

**Results:** snRNA-seq revealed a cocaine-induced, astrocyte subpopulation exhibiting increased Grm5 expression. Astrocytic mGluR5 knockdown abolished DHPG-evoked Ca²⁺ responses, confirming the receptor is functional. Knockdown did not alter cocaine self-administration but affected three phases of synaptic remodeling: (1) the de novo generation of AMPAR-silent synapses during cocaine self-administration; (2) the maturation of silent synapses into CP-AMPAR-containing synapses during abstinence; and (3) rapid synaptic re-silencing after cue re-exposure, a synaptic correlate of cocaine-memory destabilization. Expressing PMCA in astrocytes implicated astrocytic Ca²⁺ as a potential downstream signal of mGluR5 in these processes. Astrocyte-specific mGluR5 knockdown, either before self-administration or during abstinence, attenuated cue-induced cocaine seeking.

**Conclusion:** These findings identify astrocytic mGluR5 as a previously unrecognized, multi-stage regulator of NAcSh circuit remodeling and support astrocyte-neuron signaling as a core mechanism of cocaine-associated memory.

## Introduction

During development, metabotropic glutamate receptor 5 (mGluR5) on astrocytes is a critical component of the tripartite synapse, driving intracellular Ca²⁺ activity and gliotransmitter release to shape synaptic connectivity (1–3). However, mGluR5 expression levels and functional responses decline sharply after the third postnatal week (4–6), leading to the prevailing view that mGluR5-mediated effects in the adult brain are predominantly neuronal in origin. Whether this developmental silencing is universal, or whether it is bypassed in brain regions subject to experience-dependent remodeling, has not been fully examined.

The nucleus accumbens shell (NAcSh) is a region wherein drug experience induces pronounced and persistent synaptic remodeling underlying substance use disorder (SUD) (7–9). Astrocytes actively contribute to these adaptations (10–15), and intra-NAc mGluR5 antagonism attenuates multiple cocaine-related behaviors, effects traditionally attributed to neuronal mGluR5 (16–18). However, mGluR5 expression persists at low levels in astrocytes in the adult brain (1) and can be substantially elevated by heightened neural activity or pathophysiological states (19–21). We asked, therefore, whether cocaine experience upregulates astrocytic mGluR5 in the NAcSh and, if so, whether this adaptation contributes to the circuit remodeling that drives cocaine seeking.

We focused on AMPA receptor (AMPAR)-silent synapses, a key substrate of cocaine-induced NAcSh circuit remodeling (22). These immature synapses are enriched in the newborn brain and mediate the initial establishment of neural circuit connectivity. During development, some of these silent synapses mature by recruiting functional AMPARs, thereby consolidating the newly established circuits (23, 24). Because AMPAR-silent synapses do not conduct currents at hyperpolarized potentials, the minimal stimulation assay, an electrophysiological measurement developed around this feature, can be used to assess silent synapse enrichment in neural circuits (25, 26). Our previous results show that cocaine experiences generate such silent synapses on NAcSh medium spiny neurons (MSNs), and that they remain detectable for a short period of drug abstinence (27). After prolonged abstinence, some of these synapses mature by recruiting atypical Ca²⁺-permeable AMPARs (CP-AMPARs). The matured synapses persist throughout abstinence and support the cue-cocaine associative memories underlying drug relapse (22, 27–31). After prolonged abstinence, cue re-exposure causes matured synapses to rapidly re-silence, a transient reversal that defines a destabilization window for cocaine-associated memories (22, 30, 32). These three phases, generation, maintenance, and cue-induced re-silencing, provide a mechanistically tractable framework for understanding how cocaine experiences progressively shape NAcSh circuitry.

Using snRNA-seq, we show that *Grm5* (which encodes mGluR5) is expressed in NAcSh astrocytes and upregulated by cocaine self-administration in adult mice. Astrocyte-specific knockdown in vivo confirms functional mGluR5-Ca²⁺ coupling in adult NAcSh. We demonstrate that astrocytic mGluR5 is required at all three phases of silent synapse-mediated circuit remodeling in this brain region, and that astrocytic mGluR5 knockdown attenuates cue-induced cocaine seeking. These findings establish astrocytic mGluR5 as a multi-stage regulator of NAcSh circuit remodeling, challenging the view that adult astrocytic mGluR5 is functionally negligible, and identify a new dimension of astrocyte-neuron communication in cocaine use disorder.

## Materials and Methods

### Animals

Male and female mice were used equally for all experiments, excluding single-cell RNA-sequencing. No clear sex-dependent effects were observed, and all data were analyzed together as a result (See **Table S1**). Mice that were subject to cellular or behavioral tests were 14-24-weeks old and considered as young adults. For behavior and electrophysiological recordings, wild-type C57BL/6J mice of both sexes were purchased from The Jackson Laboratory (Bar Harbor, ME). For *ex vivo* Ca^2+^ imaging, mice were bred from Aldh1l1-Cre/ERT2 x ROSA26-Lck-GCaMP6f-flox lines to allow for targeted expression of GcaMP6f in astrocytes. Mice were 8-10 weeks old at the start of all experimental procedures (e.g., surgeries). Mice were housed under a 12-hr light/dark cycle (light on/off at 7:00/19:00) with food and water available *ad libitum*. All mice were single-housed following stereotaxic surgery, catheter implantation, or tamoxifen injections. All animal experiments were performed in accordance with protocols approved by the Institutional Animal Care and Use Committee at the University of Pittsburgh.

### Single-nucleus RNA sequencing

Bilateral NAcSh tissues were collected from cocaine- or saline-trained mice (n = 6 male mice per group) 21 days after the last training day (abstinence day 21), snap-frozen on dry ice, and stored at −80 °C until use. Single-nucleus isolation was performed following the 10x Genomics protocol (CG000124, Isolation of Nuclei for Single Cell RNA Sequencing), as previously described (33). snRNA-seq libraries were prepared using the GEM-X Universal 3’ Gene Expression v4 kit (10x Genomics). Isolated nuclei and barcoded gel beads, together with reverse transcription reagents, were loaded into the Chromium X system to generate single-nucleus gel bead-in-emulsions (GEMs). Following cDNA amplification and cleanup, libraries were constructed through cDNA fragmentation, end repair and A-tailing, adaptor ligation, and sample index PCR. Library concentrations were quantified using a Qubit 4.0 fluorometer (Life Technologies), and library quality was assessed using a TapeStation 2200 (Agilent Technologies). Pooled libraries were sequenced on an Illumina NextSeq 2000 using paired-end sequencing (Read 1: 28 bp; i7 index: 10 bp; i5 index: 10 bp; Read 2: 90 bp), with an average sequencing depth of ∼30,000 reads per nucleus.

To ensure high yield of nuclei and low tissue-processing variability, we pooled the bilateral NAcSh tissues from mice with the same group (n = 6/group) for single-nucleus isolation and library preparation. While pooling ensures sufficient input material and representative cell sampling, it entails a limitation that animal-level pseudobulk DE analysis cannot be performed.

### Single-nucleus RNA-seq data analysis

Single-nucleus RNA sequencing data are available in the NCBI Gene Expression Omnibus (GEO) under accession number GSE325909 (34). Values for all data points, including behavioral training and performance, are reported in the Supporting Data Values file. Custom code for Ca^2+^ imaging extraction and analysis is available on GitHub (ID: ac678c47c9ef0569578cb6b4e7d576315be2db29). The single-nucleus RNA-seq analysis script is available on GitHub (ID: 21a4afa689395d5e1f69c17300dc2393c58f82a8). Raw sequencing data were processed using Cell Ranger (v9.0.0; 10x Genomics) for sample demultiplexing, barcode processing, UMI counting, and alignment to the mouse reference transcriptome (GRCm39-2024-A). The resulting UMI count matrices were imported into Seurat (v5.3.0) (35) in R (v4.5.1) for downstream analysis. Nuclei were excluded if they contained fewer than 300 detected genes, fell within the top 2% of total UMI counts, or contained more than 15% mitochondrial gene content. Doublets were identified and removed using scDblFinder (v1.22.0) (36). After quality control and filtering, 11,029 nuclei from saline-treated mice and 17,611 nuclei from cocaine-treated mice were retained for analysis. Gene expression data were log-normalized using the Seurat function NormalizeData function and scaled using ScaleData function. The top 2,000 highly variable genes were identified using FindVariableFeatures function with the “vst” method and used to compute the first 30 principal components. Clustering was performed using the Seurat function FindClusters function. Differential gene expression between conditions was assessed using FindMarkers function with the MAST test (test.use = “MAST”), requiring a minimum expression in 20% of nuclei (min.pct = 0.2), an adjusted p value < 0.05, and a log fold-change threshold of 0.38.

### Viral Vectors

For astrocytic mGlu5 knockdown, adeno-associated virus 2/5 (AAV5) was used to express a microRNA-adapted short hairpin RNA (mGluR5-sh) targeting *Grm5*, the mouse gene for the metabotropic glutamate receptor mGluR5. The shRNA guide sequences bwG5a rc (TAGACTTCTCGGATGCTTGGAT) and bwG5a trunc (ATCCAAGCATCAGAAGTCTA) were embedded in a miR-30 backbone and expressed under the control of the astrocyte-specific GfaABC1D promoter. The virus was packaged by the UNC Vector Core (titer 2.2 x 10^13^ virus molecules/ml). The control vector (AAV5-pZac2.1 GfaABC1D-tdTomato; titer 2.2 x 10^13^ viral genomes/ml) and PMCA (AAV5-pZac2.1-GfaABC1D-mCherry-hPMCA2w/b; titer 2.2 x 10^13^ viral genomes/ml) was purchased from addgene (#44332-AAV5, #111568-AAV5) and deposited by Dr. Baljit Khakh.

### Immunofluorescent staining and Confocal microscopy

Following behavioral testing, mice were transcardially perfused with 1% paraformaldehyde in 0.1 M sodium phosphate buffer, followed by 4% paraformaldehyde (PFA) in 0.1 M phosphate buffer. Brains were then removed and postfixed in 4% PFA overnight at 4°C. Following postfix, whole brains were stored in 30% sucrose in phosphate buffer with 0.1% sodium azide at 4°C until sectioning. Floating sections were washed 3x5 min in PBS then permeabilized by 0.1% triton X-100 for 15 min. Sections were washed an additional 3x5mins in PBS and then blocked with 5% normal donkey serum in PBS for 2h. Sections were incubated overnight with a primary antibody against NeuN (1:500; anti-mouse; Cell Signaling Technology, #94403) or GFAP (1:500; anti-rabbit; Agilent/Dako, #Z0334). The following day, sections were washed 3x5 min in PBS and incubated for 2-hr at room temperature with the secondary antibody (1:1000; Alexa Fluor 594–conjugated donkey anti-mouse IgG; Invitrogen, Thermo Fisher Scientific, #A-21203; Alexa Fluor 488–conjugated donkey anti-rabbit IgG; Invitrogen, Thermo Fisher Scientific, #A21206). Sections were imaged on a Leica TCS SP5 confocal microscope controlled by the Leica Application Suite software. Images were acquired with a 5× air objective or 40× and 60× oil-immersion objectives.

### Astrocytic cultures

Primary astrocyte cultures were prepared from the striatum of postnatal day 0-1 (P0-P1) mice of either sex. Dissection and dissociation were performed as previously described (37). Cells were plated at a density of 5x104 cells per well in a poly-D-lysine-coated 24-well plate in 5% serum medium, MEM with Earle’s salts (Millipore Sigma M4655), supplemented with 5% fetal bovine serum and 0.2% MITO+ Serum-Extender (Corning, #355006). At 4 days in vitro (DIV4), cultures were transduced with 1 µl AAV per well. Cells were lysed and harvested on DIV28 with SDS-PAGE sample buffer.

### Western Blotting

Samples were separated by SDS-PAGE and transferred to nitrocellulose membranes. mGluR5 expression was detected using an anti-mGluR5 primary antibody (Cell Signaling), and β-actin (GenScript) expression was used as the equal loading control. Proteins were detected using IRDye 800CW Goat anti-Rabbit IgG (LI-COR) and Superclonal Alexa Fluor488 Goat anti-Mouse IgG (Invitrogen) secondary antibodies. Membranes were imaged on a LI-COR Odyssey imaging system, and band intensities were quantified using Image Studio software. mGluR5 signal intensities were normalized to the β-actin levels.

### Stereotaxic Virus Injections

Bilateral stereotaxic injections were used to deliver AAV-vectors to the NAcSh (38–41). Briefly, mice were anesthetized using an intraperitoneal injection of ketamine/xylazine (50/5 mg/kg). Mice were considered properly anesthetized by the absence of a righting reflex and/or pedal withdrawal reflex in response to a hind paw pinch. Before surgery, mice were given a subcutaneous injection of Carprofen (5mg/kg) and then head fixed in a stereotaxic frame (Stoelting Co). 0.5 μL of AAV was delivered at a rate of 0.333 μL/min to each hemisphere using a 5-μL Hamilton syringe affixed to a 33-gauge stainless steel, beveled needle (Nanofil, NF33BV) under control of a UMP3 Micro4 pump (World Precision Instruments). Coordinates for the NAcSh relative to Bregma: AP +1.60mm, ML ± 0.54. DV 4.55. After infusion, the needle was left in place for an additional 8 minutes to allow for proper diffusion at injection site and minimize backflow.

### Catheter Implantation

Self-administration surgery was performed as described previously (38–41). Under deep anesthesia (ketamine/xylazine; 50/5 mg/kg), silastic catheter tubing (length, 7 cm; inner diameter, 0.30 mm; outer diameter, 0.64 mm) was advanced approximately 1 cm into the right jugular vein. The distal end was led subcutaneously and connected to a Vascular Access Button (instech) that was implanted subcutaneously between the scapulae. Mice were allowed to recover for 4-5 days following surgery, during which general health and body weight were monitored. During the recovery period, catheters were flushed daily with sterile saline containing heparin (10 units/ml) and gentamicin (5 mg/ml) to prevent catheter obstruction and infection. During the training period, catheters were flushed daily with sterile saline containing heparin (10 units/ml) to prevent catheter obstruction.

### Self-administration apparatus

All behavioral experiments were conducted in operant conditioning chambers (Med Associates) enclosed in sound-attenuating cabinets. Each chamber (15.24 x 13.34 x 12.7 cm^3^) was equipped with a retractable active and inactive lever, a pump/tether for intravenous drug delivery, a conditioned stimulus (CS light), and a house light. The CS light was positioned above the active lever. No food or water was available in the chamber during training or testing sessions.

### Cocaine self-administration training

Cocaine self-administration began 4-5 days after catheter surgery. Mice received no prior training or food/water restriction, but underwent a 12hr “overnight” training session on day 0 to facilitate self-administration acquisition followed by a ∼24-hr recovery period. Mice that failed to acquire at least 80 cocaine infusions during the overnight session were excluded from further training. The subsequent 5-d of self-administration training were limited to 2-hrs. During overnight and limited-access training sessions, active lever presses resulted in a cocaine infusion (0.75 mg/kg, fixed ratio 1) that coincided with presentation of the conditioned stimulus (CS) and house light illumination. CS illumination and house light illumination lasted for 20-s. During the 20-s house light period, additional active lever presses were recorded but did not result in additional cocaine infusions. After the timeout, the house light was turned off, and the next active lever press resulted in a cocaine infusion, CS presentation, and 20-s timeout. Inactive lever presses were recorded but had no reinforcement. The same or similar procedures have been widely used in previous studies (30, 42). After 5-d self-administration training, mice were returned to their respective home cages and remained there during abstinence. Abstinence lasted for either 1 day or 45 days, depending on the experiment. Separate cohorts of mice were trained for behavioral versus electrophysiological testing, as well as experiments at different abstinence timepoints. Cocaine-trained mice that failed to reach the training criteria (minimum 15 infusions per session, 70% active-to-inactive lever press ratio) were excluded from further testing and analysis. Mice with high inactive lever pressing (low active-to-inactive lever press ratio) were excluded under the assumption that high inactive lever pressing is a result of unconditioned motor-stimulating effects rather than learned operant responses.

### Cue-induced Drug seeking and Cue Re-exposure

On abstinence day 45, mice were separated into groups for behavioral testing (cue-induced drug seeking) or electrophysiology (cue re-exposure only). To test cue-induced drug seeking, mice were returned to the operant conditioning chamber used for self-administration testing for 1-hr. During the session, active lever presses resulted in illumination of the CS and house lights but no cocaine infusion. Inactive lever presses were recorded but did not result in CS or house light illumination. After behavioral testing, mice were perfused and injection sites were confirmed using confocal microscopy (detailed under Immunofluorescent staining and Confocal microscopy). For electrophysiological analysis, mice were returned to the same cage used for self-administration for a 10-m re-exposure session. During this session, active lever presses resulted in illumination of the CS and house lights but no cocaine infusion. Inactive lever presses were recorded but did not result in CS or house light illumination. The 10-min session began once the first active lever press occurred to ensure re-exposure to the CS. Latencies to first press are reported in Figure S6.

### Preparation of Acute brain slices

Mice were decapitated while under deep isoflurane anesthesia. For NAc-containing slices, 250 μm coronal sections were prepared using a VT1200S vibratome (Leica) in 4°C cutting solution containing (in mM): 135 N-methyl-D-glucamine, 1 KCl, 1.2 KH₂PO₄, 0.5 CaCl₂, 1.5 MgCl₂, 20 choline bicarbonate, and 11 glucose. The solution was saturated with 95% O₂ / 5% CO₂ with an adjusted pH of 7.4. Osmolality was adjusted to 305-309 mmol kg⁻¹. Coronal sections were incubated in artificial cerebrospinal fluid (aCSF) containing (in mM): 119 NaCl, 2.5 KCl, 2.5 CaCl₂, 1.3 MgCl₂, 1 NaH₂PO₄, 26.2 NaHCO₃, and 11 glucose, with osmolality adjusted to 285– 295 mmol kg⁻¹. Slices were placed in oxygenated aCSF (95% O₂ / 5% CO₂) for 30 min at 37°C and subsequently maintained at 20–22°C for at least 30 min before experimentation—a standard procedure for slice electrophysiology (29, 43, 44)

### Electrophysiological Recordings

All recordings were made from MSNs located in the medial NAcSh. Neurons in proximity to fluorescently labeled astrocytes were preferentially selected. Slices that did not contain visible fluorescent signal were excluded from recording. During recordings, slices were superfused with artificial cerebral-spinal fluid (aCSF) preheated to 30–32°C using a feedback-controlled in-line heater (Warner). aCSF was oxygenated (95% O₂ / 5% CO₂) continually throughout recording. To measure minimal stimulation-evoked responses, recording electrodes (2–5 MΩ) were filled with a Cs⁺-based internal solution containing (in mM): 135 CsMeSO₃, 5 CsCl, 5 TEA-Cl, 0.4 EGTA (Cs), 20 HEPES, 2.5 Mg-ATP, 0.25 Na-GTP, and 1 QX-314 (Br), pH adjusted to 7.3. Picrotoxin (0.1 mM) was included in the aCSF during all recordings to inhibit GABA_A_ receptor-mediated currents. Presynaptic afferents were stimulated using a constant-current isolated stimulator (Digitimer) through a monopolar electrode (glass pipette filled with aCSF). Series resistance was typically 15-25 MΩ, left uncompensated but monitored continuously. Cells exhibiting changes in series resistance >20% were excluded from analysis. Synaptic currents were recorded using a MultiClamp 700B amplifier, filtered at 2.6–3 kHz, amplified fivefold, and digitized at 20 kHz.

Silent synapses were assessed using the minimal stimulation assay as previously described (27, 29, 30, 45–47). To assess the impact of sh-mGluR5 knockdown on silent synapses generation, recordings were performed on abstinence day 1. To assess the impact of shmGluR5-knockdown on cocaine-generated synapse maintenance and cue-induced dynamics, recordings were performed on abstinence day 45. After obtaining small (20-50 pA) EPSCs at −70 mV, stimulation intensity was gradually reduced until synaptic failures and successes could be clearly distinguished. Stimulation intensity and frequency were then held constant for the remainder of the experiment. For each neuron, 50–100 traces were recorded at −70 mV and +50 mV, and recordings were repeated for one to two additional rounds. Only neurons exhibiting stable failure rates (changes <20% between rounds) were included in the analysis. Failures and successes were visually scored in a blinded manner to minimize bias. The percentage of silent synapses was calculated based on two assumptions: (1) presynaptic release sites are independent, and (2) release probability is identical across all synapses, including silent synapses. Under these assumptions, silent synapse percentage was calculated as:

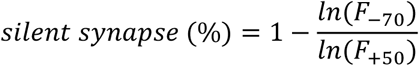

where F−70 and F+50 represent failure rates at −70 mV and +50 mV, respectively (48). Even when these assumptions were not strictly met, this equation was used to qualitatively predict changes in silent synapse levels, as previously validated (46).

### Ex vivo Ca^2+^ imaging

Aldh1|1-Cre/ERT2 and ROSA26-Lck-GCamP6f-flox-GFP transgenic mice were crossed for targeted, tamoxifen-inducible GCamP6f expression in astrocytes (The Jackson Laboratory, stock nos. 029655 and 029626, respectively). Male and female double-transgenic mice (age 8-10 weeks) first received intra-NAcSh injections of either AAV-GfaABC1D-shmGlu5-mCherry or AAV-GfaABC1D-tdTomato. One week later, mice received five daily intraperitoneal tamoxifen injections (100 mg/kg, dissolved in corn oil) to induce GCamP6f expression. 3 weeks after the final tamoxifen injection, coronal brain slices (200-μM thick) containing the shell region of the nucleus accumbens were prepared for imaging as described in the “preparation of acute brain slice” section. Briefly, 200 μM thick slices were sectioned in ice cold cutting solution then transferred to ACSF and held at ∼34°C. Slices were then moved to room temperature for 30 minutes before imaging. Cutting solution and ACSF were constantly saturated with 95% O2 and 5% CO_2_.

A Hamamatsu ORCA-ER c4742 CCI camera mounted to an Olympus BX51W1 microscope with a 488-nm filter was used to capture GAcmP6f fluorescent signals. Image capture was done with a fixed exposure time of 500 ms and frame speed of 2fps. During imaging, fresh ACSF was constantly superfused over the slice at room temperature. ACSF contained TTX (1 μM) and LY367385 (50 μM) to inhibit action potential firing and mGlu1A activation, respectively. Slices were incubated with antagonists for 5-10 minutes before imaging to allow for proper diffusion. Imaging was confined to the medial ventral portion of the NAcSH through a 40x water immersion objective and to areas with robust virus expression. Baseline GCaMP6F activity was imaged for 3 minutes followed by perfusion of DHPG (200 μM) for an additional 3 minutes.

Fluorescence signals were pre-processed in ImageJ using the rolling ball algorithm to remove uneven background illumination across frames. Each video was then subjected to motion correction, source extraction, and deconvolution in Python using the Calcium Imaging Analysis (CaImAn) software package. Motion correction was performed using the NoRMCorre algorithm, and fluorescence signals were further processed with a high-pass filter. A modified version of the constrained nonnegative matrix factorization framework (CNMF-E), specialized for de-mixing and de-noising one-photon imaging data, was used to extract fluorescent signals. The spatial-temporal features (including shapes, locations, and peaks of Ca²⁺ transients) extracted by CNMF-E were subsequently used to identify and classify fluorescent events. To isolate high-signal astrocytic activities and minimize noise and neuropil contamination, only fluorescent events with a signal-to-noise ratio (SNR) greater than 2 were retained for further analysis. A custom Python script was developed to analyze Ca²⁺ transients. For heat maps and event analysis, the fluorescent signals of individual AOIs were converted to z-scores and then averaged across the slice. To calculate the number of events per slice, individual z-score traces were used to identify peaks that exceeded 2 STDs above the mean. The number of events per AOI were then averaged across the slice to represent the population average.

### Drugs and Reagents

Cocaine hydrochloride (HCl), provided by the NIDA Drug Supply Program, was dissolved in 0.9% NaCl saline. Ketamine and xylazine, purchased from a Drug Enforcement Administration–designated vendor at the University of Pittsburgh, were mixed for anesthesia. All other chemicals were purchased from Sigma-Aldrich, Tocris, J.T. Baker, Fluka, or Alomone Labs.

### Data acquisition and Analysis

All results presented as mean ± s.e.m. All data collection was randomized. Data distribution was assumed to be normal but never formally tested. No statistical analysis was used to predetermine sample size. Sample sizes were based on our previous studies that used similar experimental techniques. All data was analyzed offline with investigators blind to the experimental conditions.

Repeated experiments for the same group were pooled together for statistical analysis. A total of 342 mice were used for this study, in which 185 were excluded from final data analysis for the following reasons: 1) 102 mice were excluded for catheter failure or failure to reach the self-administration criteria; 2) 15 mice were excluded from in vivo behavioral experiments due to off-target virus expression; 3) 68 mice were excluded from slice electrophysiological experiments due to complications that arose during recordings, such as poor virus expression or recording failures.

For electrophysiology and Ca^2+^ imaging experiments, sample size is presented as n/N, where n = cell for electrophysiology, n = slice for Ca^2+^ imaging, and N = mouse number for both. For behavioral experiments, sample size is presented as n, which represents the number of mice. Cell-based statistical analysis was used for electrophysiological experiments. Slice-based statistical analysis was used for Ca^2+^ imaging and immunofluorescent experiments. Animal-based statistics were used for behavioral experiments. Statistical significance was assessed using unpaired *t*-tests, one-way analysis of variance (ANOVA) or two-way ANOVA. Post-hoc analysis used the Bonferroni correction. Two-tailed tests were performed for all-analyses.

Statistical significance was set at *P* < 0.05. Statistical analysis was performed in GraphPad Prism (v.11). All main statistical results are presented in the main text with additional results in the supplementary documents.

## Results

### Cocaine self-administration upregulates Grm5 expression in NAcSh astrocytes

To examine whether cocaine experience regulates mGluR5 expression in NAcSh astrocytes, we performed snRNA-seq on NAcSh tissue from mice following cocaine or saline self-administration. UMAP (Uniform Manifold Approximation and Projection) visualization identified major cell populations including microglia, astrocytes, and multiple MSN subtypes in both saline- and cocaine-trained mice (**Figure. 1A,B**). Re-clustering of the astrocyte population revealed three transcriptionally distinct astrocyte subpopulations (astrocyte 1 - 3), with astrocyte clusters 2 and 3 substantially expanded in cocaine exposed mice, indicating prominent transcriptomic alterations in subsets of NAcSh astrocytes following cocaine exposure (**Figure. 1C,D**).

**Figure 1.**
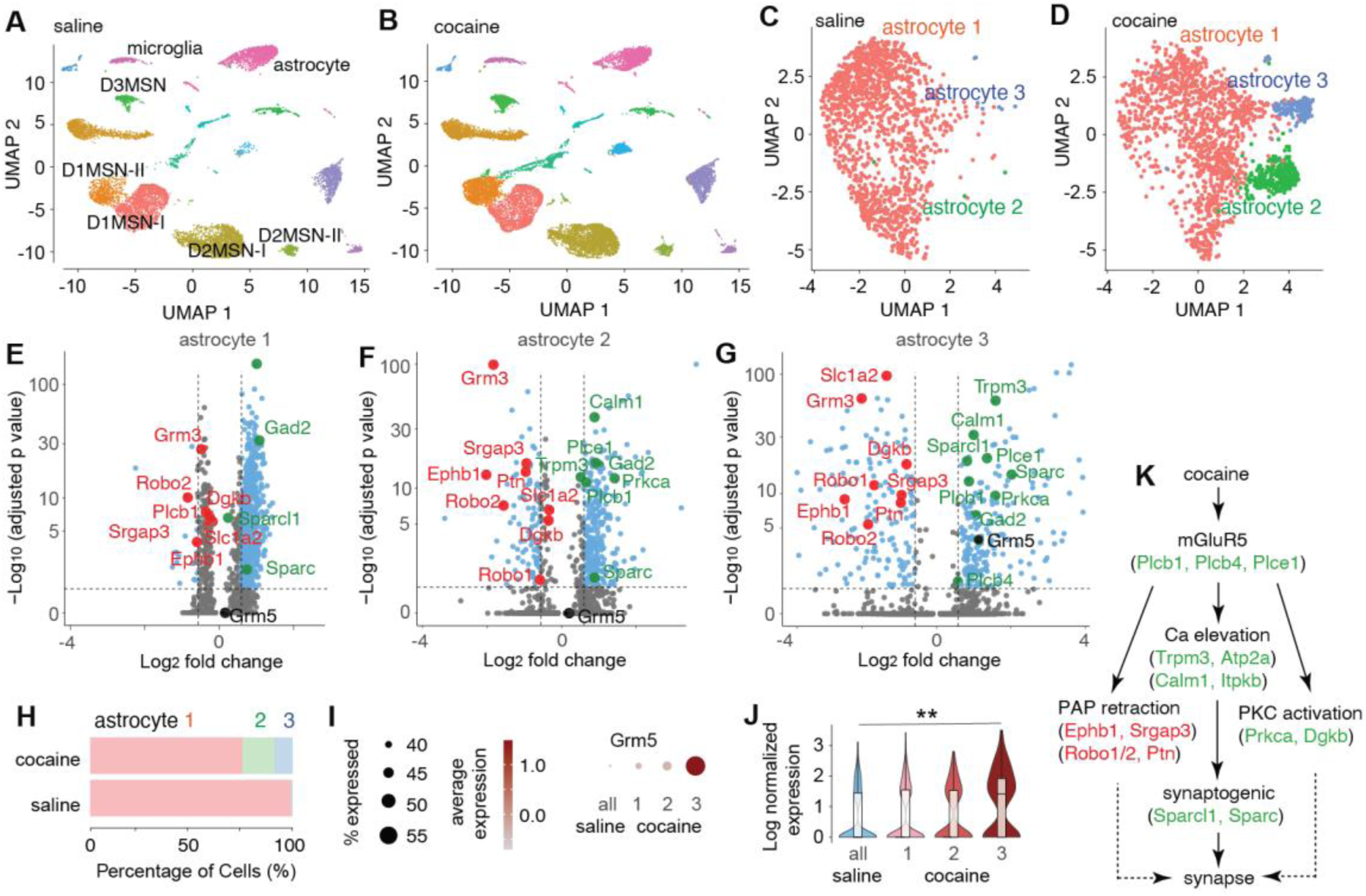
Cocaine self-administration upregulates *Grm5* expression in NAcSh astrocytes. **A,B** UMAP plots showing snRNA-seq clustering of NAcSh cell populations from saline-(**A**) and cocaine-(**B**) self-administering mice, identifying major cell types including astrocytes, microglia, subtypes of MSNs (e.g., D1MSN-I, D1MSN-II, D2MSN-I, D2MSN-II, and D3MSN), and other subpopulations. **C,D** Re-clustering of the astrocyte population from saline-(**C**) and cocaine- (**D**) conditions revealing three transcriptionally distinct astrocyte subpopulations: astrocyte clusters 1, 2, and 3. Astrocyte clusters 2 and 3 are induced de novo in cocaine mice. **E-G** Volcano plots showing DEGs that are up-(green) and downregulated (red), as well as not significantly altered (grey) in astrocyte cluster 1 (**E**), astrocyte cluster 2 (**F**), and astrocyte cluster 3 (**G**) comparing cocaine versus saline mice. Selected genes relevant to mGluR5 signaling, Ca²⁺ homeostasis, synaptogenesis, and perisynaptic process dynamics are annotated. **H** Summary showing proportion (%) of three astrocyte clusters in saline- and cocaine-trained mice. **I** Dot plot showing Grm5 expression across astrocyte subpopulations 1, 2, and 3 in saline and cocaine mice. Dot size indicating % of expressing cells; color intensity indicating average expression level. **J** Violin plots showing log-normalized *Grm5* expression across astrocyte clusters 1 (red), 2 (green), and 3 (blue), demonstrating highest expression in cluster 3 and upregulation following cocaine self-administration (adjusted p < 0.01 astrocyte 3 versus astrocyte 1 or 2, Wilcoxon rank0sum test followed by Bonferroni correction). **K** Schematic summarizing the proposed signaling model in which cocaine activates astrocytic mGluR5, triggering PLCβ-mediated Ca²⁺ elevation, PKC activation, PAP retraction, and release of synaptogenic factors, representing three separable pathways potentially regulating synaptogenesis or synaptic state. Up- and downregulated DEGs are indicated in green and red, respectively.

Differential gene expression analysis, comparing each cell subpopulation in cocaine mice against the pooled saline astrocyte populations, revealed distinct but partially overlapping transcriptional signatures across the three astrocyte clusters (**Figure. 1E-G**). In saline mice, we pooled three astrocyte clusters together because of the small sizes of clusters 2 and 3 (**Figure. 1H**). In cocaine group-trained mice, Grm5 in astrocyte cluster 3 was significantly upregulated compared to saline control (log2FC = 1.13, padj = 0.00), with no changes in clusters 1 or 2 (p-adj = 1.0). Dot plot and violin plot analyses confirmed that *Grm5* expression was detectable across all three subpopulations and elevated following cocaine self-administration. Specifically, in cocaine-trained mice, Grm5 experssion in astrocyte cluster 3 was increased compared to saline mice [log_2_FC = 1.13, p-adj < 0.01) with no changes in clusters 1 and 2 (p-adj = 1.00; **Figure. 1I,J**).

Consistent with our early study (49), we again detected an upregulation of Atp2b2, an isoform of PMCA gene, in both clusters 2 and 3 (cluster 2: log2FC = 0.63, p-adj = 0.00; cluster 3: log2FC = 0.78, p-adj = 0.00), and an upregulation of Atp2b in cluster 2 (log2FC = 0.33, p-adj = 0.01) following cocaine. Overexpression of the PMCA protein in the dorsal striatum increases cue-induced reinstatement of drug seeking (50), suggesting a pro-seeking effects of PMCA genes. In astrocyte cluster 3, we also observed a downregulation of Crym after cocaine (log2FC = -1.78, p-adj = 0.00), an astrocytic gene that has been implicated in perseverative behaviors (51).

Beyond our current findings, other studies demonstrate that cocaine also altered gene expressions associated with PLCβ-Ca²⁺ signaling (*Plcb1, Plce1, Trpm3, Calm1*) (20, 52), perisynaptic process retraction (*Ephb1, Srgap3, Robo1/2, Ptn*) (53), PKC activation (*Prkca, Dgkb*) (20), and synaptogenic secreted factors (*Sparcl1, Sparc*) (54). These results combined with our current findings converge on at least three pathways that potentially regulate glutamatergic synapse formation and dynamics (**Figure. 1K**).

Together, while RNA-seq results do not readily infer protein changes, the above results do reveal that NAcSh astrocytes express *Grm5*, and that cocaine self-administration upregulates its expression in a transcriptionally distinct astrocyte subpopulation primed for enhanced mGluR5 downstream signaling.

### Astrocyte-specific mGluR5 knockdown abolishes DHPG-induced astrocytic Ca^2+^ activity

To functionally validate astrocytic mGluR5 in the adult NAcSh, we developed an astrocyte-specific mGluR5 knockdown strategy using an AAV2/5-delivered short hairpin RNA (mGluR5-sh) under the astrocyte-specific GfaABC1D promoter (10, 55, 56). Immunofluorescence confirmed that mGluR5-sh expression (mCherry reporter) was restricted to the NAcSh and colocalized with GFAP but not NeuN (**Figure. 2A-C,F**). Western blot analysis of cultured striatal astrocytes verified a ∼70% reduction in mGluR5 protein levels (**Figure. 2D,E**). This initial validation from cultured cells prompted our next experiment to examine the knockdown efficacy in adult brain preparations.

**Figure 2.**
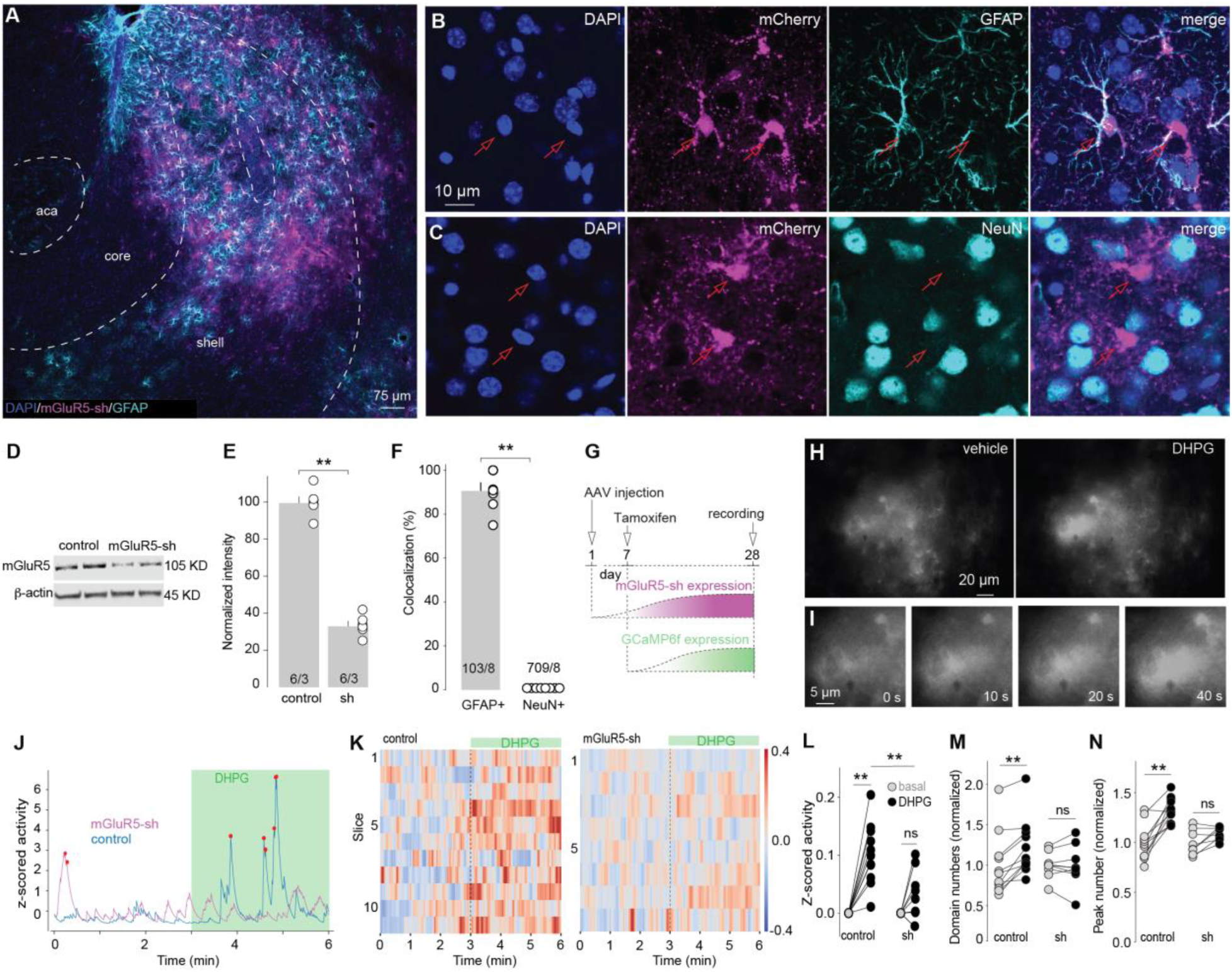
Astrocyte-specific mGluR5 knockdown abolishes DHPG-induced astrocytic Ca²⁺ activity in the NAcSh. **A** Confocal image showing viral expression of mGluR5-sh (mCherry) across the NAcSh, with GFAP immunostaining (cyan) and DAPI nuclear staining (blue). Dashed lines demarcating the anterior commissure (aca), NAc core, and NAcSh. **B** Example images showing colocalization of mCherry (mGluR5-sh, magenta) with GFAP (cyan) in the NAcSh. Red arrows indicating double-labeled cells. **C** Example images showing absence of colocalization between mCherry (magenta) and NeuN (cyan), confirming astrocyte specificity of viral expression. Red arrows indicating mCherry-positive, NeuN-negative cells. **D** Representative western blot showing mGluR5 (∼105 kD) and β-actin (∼45 kD) protein levels in control and mGluR5-sh NAcSh cells. **E** Summary of normalized mGluR5 protein intensity in control and mGluR5-sh cells (in %: control, 100.0 ± 3.1, n/m = 6 wells / 3 cultures; shRNA, 33. 6 ± 2.3, n/m = 6/3; t_10_ = 17.5, p < 0.01, t-test). **F** Summary of mCherry colocalization with GFAP-positive versus NeuN-positive cells, confirming predominant astrocytic expression of the viral construct (in %: GFAP+/sh+, 91.4 ± 3.1, n/m = 103 cells / 8 slices; NeuN+/sh+ = 0.0 ± 0.0, n/m = 709/8; t_14_ = 29.4, p < 0.01, t-test). **G** Experimental timeline showing virus injection (day 1), tamoxifen administration (day 7), and Ca²⁺ imaging recording (day 28), with schematic of overlapping mGluR5-sh and GCaMP6f expression windows. **H** Example GCaMP6f fluorescence images from control NAcSh astrocytes before (vehicle) and during bath application of DHPG (200 µM), showing Ca²⁺ elevation. **I** Time-lapse GCaMP6f images from a NAcSh astrocyte during DHPG (200 µM) perfusion at four consecutive timepoints: 0, 10, 20, and 40 seconds, illustrating the temporal dynamics of the Ca²⁺ response. **J** Example time-series trace of z-scored astrocytic Ca²⁺ activity in a control (blue) and mGluR5-sh (purple) slice showing Ca²⁺ transients before and during DHPG application (green shading). Red dots indicating transient peaks. **K** Heatmaps of population level, averaged domain activity from individual NAcSh slices expressing either control (left) and mGluR5-sh (right) before and during DHPG application. **L-N** Summaries of DHPG-evoked Ca²⁺ domain numbers (relative z-score changes: control, 0.1 ± 0.0, n/m = 11 slices / 2 mice; sh, 0.0 ± 0.0, n/m = 8/2 mice; F_1,17_ = 8.6, p < 0.01, two-way ANOVA; p < 0.01, virus x drug, Bonferroni posttests; **L**), peak numbers (during DHPG relative to aCSF perfusion: control, 1.2 ± 0.1, n/m = 11/2 mice; sh, 1.0 ± 0.1, n/m = 8/2; *F*_1,18_ = 15.4, p < 0.01, two-way ANOVA; p < 0.01 virus x drug, Bonferroni posttests; **M**), and peak amplitude (during DHPG relative to aCSF perfusion: 1.3 ± 0.0, n/m = 11/2; sh, 1. 1 ± 0.0, n = 8/2; *F*_1,17_ = 9. 8, p < 0.01, two-way ANOVA; p < 0.01, virus x drug, Bonferroni post-test; **N**) in control and mGluR5-sh NAcSh astrocytes under basal (gray circles) and DHPG (black circles) conditions. **p < 0.01, ns p > 0.05.

To assess the functional consequence of *Grm5* knockdown, we generated Aldh1/1-Cre/ERT2 x ROSA26-Lck-GCaMP6f-flox mice with tamoxifen-inducible astrocyte-specific GCaMP6f expression and co-expressed mGluR5-sh-mCherry in NAcSh astrocytes via AAV2/5-GfaABC1D (**Figure. 2G**). In NAcSh slices from control mice, bath application of the group I mGluR agonist DHPG (200 µM) elevated astrocytic Ca²⁺ activity, as shown by GCaMP6f fluorescence imaging (**Figure. 2H-J**). This response was broadly distributed across astrocytes in control slices but attenuated in astrocytes from mGluR5-sh slices, as shown by heatmap analysis (**Figure. 2K**). Quantitatively, DHPG increased Ca²⁺ domain numbers, peak frequency, and peak amplitude in control astrocytes, and all three measures were attenuated by mGluR5-sh expression (**Figure. 2N**).

These results establish that adult NAcSh astrocytes express functional mGluR5 coupled to intracellular Ca²⁺ signaling, and that this coupling is selectively disrupted by astrocyte-targeted mGluR5-sh. Furthermore, while the above viral approach did not distinguish between the three astrocyte clusters, the impact of Grm5 knockdown would be attributable predominantly to cluster 3, given its substantially higher Grm5 abundance than clusters 1 and 2 (**Figure. 1I,J**).

### Astrocytic mGluR5 is required for cocaine-induced generation of silent synapses

To determine whether astrocytic mGluR5 is required for cocaine-induced silent synapse generation, we expressed mGluR5-sh in NAcSh astrocytes four weeks prior to cocaine self-administration (**Figure. 3A,B**). Control (GfaABC1D-tdtomato) and mGluR5-sh mice acquired cocaine self-administration similarly, with comparable active lever presses and cocaine infusions across training (**Figure. 3C,D**), confirming that astrocytic mGluR5 knockdown did not affect cocaine intake or operant learning.

**Figure 3.**
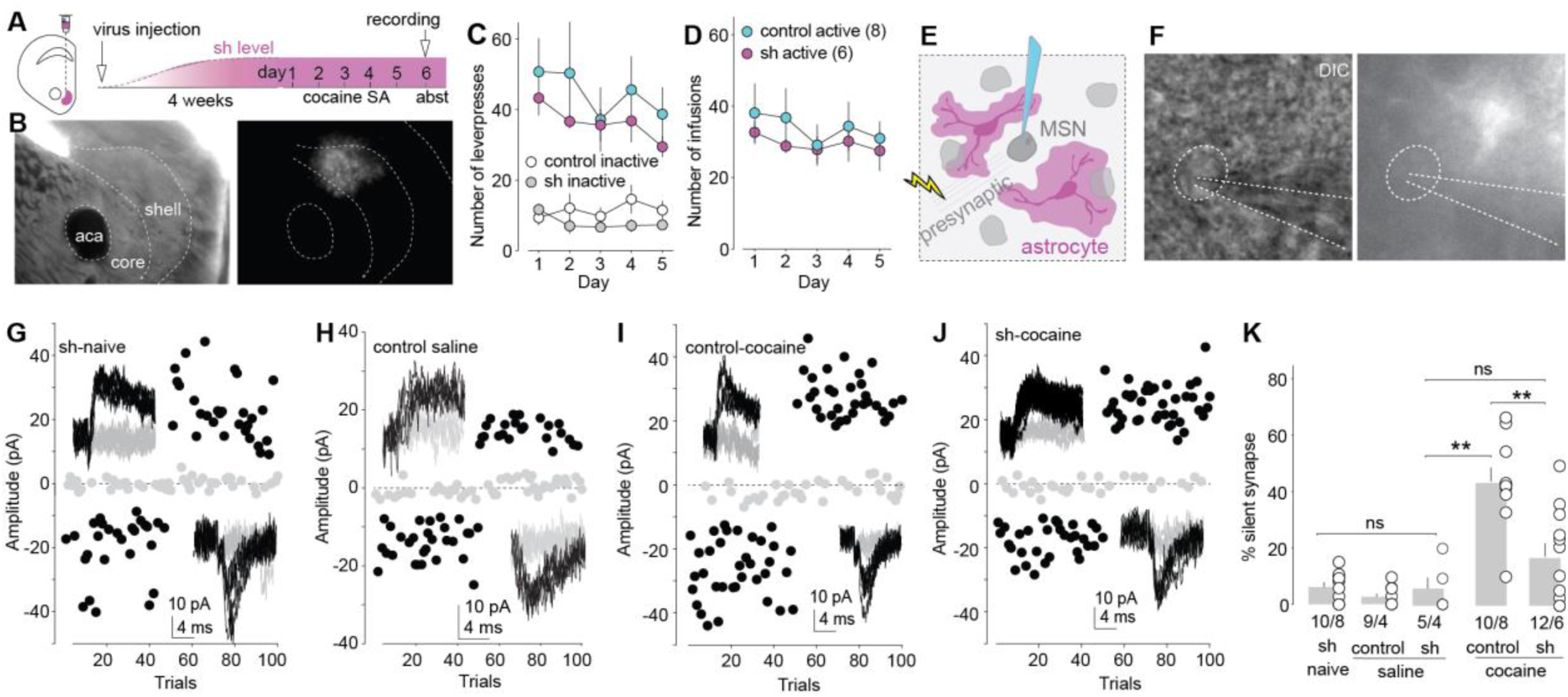
Astrocytic mGluR5 is required for cocaine-induced generation of silent synapses. **A** Experimental timeline showing virus injection 4 weeks prior to cocaine self-administration (SA), followed by abstinence (abst) and electrophysiological recording. The pink shading indicates the period and presumed intensity of mGluR5-sh expression. **B** Image showing viral expression (white) confined to the NAcSh, with dashed lines demarcating the anterior commissure (aca), NAc core, and shell subregions. **C,D** Summaries of lever presses (F_2.67,32.04_ = 0.4, p = 0.71; **C**) and cocaine infusions (F_2.52,30.27_ = 0.3, p = 0.81; **D**) across 5 days of cocaine self-administration training in control and mGluR5-sh animals, showing comparable acquisition and cocaine intake between groups. **E,F** Diagram (**E**) and DIC images (**F**) illustrating the electrophysiological recording was made from an MSN adjacent to astrocytes expressing virally transduced fluorescence. **G-J** Example minimal stimulation recordings showing EPSC amplitudes across 100 trials at −70 mV and +50 mV holding potentials from sh-naive (**G**), control-saline (**H**), control-cocaine (**I**), and mGluR5-sh-cocaine (**J**) mice. Black versus gray dots indicating assumed successes versus failures. **K** Summary showing low % of silent synapses in sh-naive and control-saline mice and high % in control-cocaine mice, and this cocaine-induced increase in % silent synapse was attenuated in mGluR5-sh mice (in %: sh-naïve, 6.18 ± 1.68, n/m = 10 cells / 8 mice; control-saline, 2.6 ± 1.2, n/m = 9/4; control-cocaine, 43.6 ± 5.1, n/m = 10/8; sh-saline, 6.5 ± 4.3, n/m = 5/4; sh-cocaine, 17.0 ± 4.7, n/m = 12/6; *F*_4,41_ = 18.2, p < 0.01, one-way ANOVA, Bonferroni posttests). **p < 0.01; ns p > 0.05.

Using a minimal stimulation assay (27, 30, 46, 48, 57, 58), we recorded NAcSh MSNs adjacent to mGluR5-sh or control-expressing astrocytes (**Figure. 3E,F**) and compared EPSC failure rates at hyperpolarized (−70 mV) versus depolarized (+50 mV) holding potentials to assess silent synapse levels (**Figure. 3G-J, Figure. S3C**) on abstinence day 1, when cocaine-generated silent synapse numbers are highest (27). In both nondrug control groups − drug-naïve mice expressing mGluR5-sh and saline-administering mice without mGluR5-sh − silent synapse levels were comparably low, indicating that mGluR5-sh expression has no effect on basal silent synapse levels (**Figure. 3K**). Cocaine mice without mGluR5-sh showed the expected increase in silent synapse levels during early abstinence, consistent with previous results of cocaine-induced synaptogenesis (**Figure. 3K**). This increase was abolished in cocaine mice expressing mGluR5-sh (**Figure. 3K**).

These results establish that astrocytic mGluR5 is required for cocaine-induced generation of silent synapses in NAcSh MSNs, positioning it as an essential upstream regulator of cocaine-driven synaptogenesis. This response was seen across all recorded MSNs, which suggests that it holds for both D1-type and D2-type MSNs.

### Astrocytic mGluR5 is required for the maintenance of cocaine-generated synapses

Having established that astrocytic mGluR5 is required for silent synapse generation, we next asked whether it also supports the maintenance of these synapses as they mature into fully functional, CP-AMPAR-containing synapses during abstinence (7, 29, 30). To address this, mGluR5-sh or control virus was injected into the NAcSh ∼3 weeks after cocaine self-administration (**Figure. S-4**), when cocaine-generated silent synapses have already matured (**Figure. 4A**). Recordings were performed 30 days later (day 51), by which time mGluR5-sh expression has peaked (**Figure. 4A-E**) and most dynamic changes induced by acute cocaine exposure and withdrawal are expected to be reconciled or stabilized, leaving only the persistent alterations that underlie a long-term motivational state and drive cue-induced cocaine seeking (30, 42, 59). In cocaine mice without mGluR5-sh, basal silent synapse levels were low, comparable to saline mice. Perfusion of a CP-AMPAR-selective antagonist, Naspm (200 μM), restored high silent synapses levels, confirming that a substantial proportion of cocaine-generated synapses were preserved in a mature, CP-AMPAR-containing state across prolonged abstinence (**Figure. 4F**). In cocaine mice expressing mGluR5-sh, basal silent synapses levels were similarly low, but Naspm-induced recovery was attenuated, indicating that fewer mature, CP-AMPAR-containing synapses were present (**Figure. 4F**).

**Figure 4.**
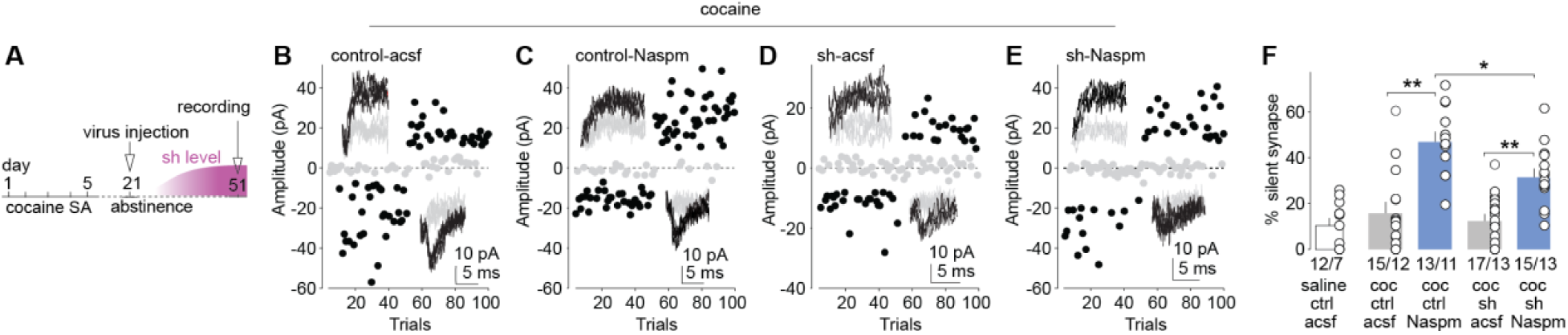
Astrocytic mGluR5 supports maintenance of cocaine-generated synapses during abstinence. **A** Experimental timeline showing cocaine self-administration (days 1-5), virus injection (day 21), abstinence (days 6-51), and electrophysiological recording (day 51; abstinence day 45). The pink shading indicates the period and presumed intensity of mGluR5-sh expression. **B-E** Example minimal stimulation recordings from control slices in acsf (**B**), control slices in Naspm (**C**), mGluR5-sh slices in aCSF (**D**), mGluR5-sh slices in Naspm (**E**), taken from cocaine-trained mice. **F** Summary showing that levels of silent synapses in control slices from cocaine mice were low in acsf but increased upon Naspm perfusion, and this Naspm-induced recovery of silent synapse level was compromised in mGluR5-sh slices (in %: saline-control-aCSF, 12.1 ± 2.7, n/m = 12/7; cocaine-control-aCSF, 16.3 ± 4.5, n/m = 15/12; cocaine-control-Naspm, 47.4 ± 4.0, n/m = 13/11; cocaine-sh-aCSF, 12.9 ± 2.6, n/m = 17/13; cocaine-sh-Naspm, 31.9 ±3.4; n/m = 15/13; *F*_4,67_ = 17.78, p < 0.01, one-way ANOVA; p < 0.01 cocaine-control-aCSF vs cocaine-control-Naspm, p < 0.01 cocaine-sh-aCSF vs cocaine-sh-Naspm, p = 0.03 cocaine-control-Naspm vs cocaine-sh-Naspm, Bonferroni posttests). *p<0.05; **p<0.01.

Because mGluR5-sh was introduced after synapses had already matured, the reduced Naspm recovery reflects a loss of synapse maintenance rather than impaired generation. These results, therefore, establish that astrocytic mGluR5 is required for the long-term maintenance of cocaine-generated synapses during abstinence.

### Astrocytic mGluR5 mediates re-silencing dynamics of cocaine-generated synapses

Cue re-exposure after prolonged abstinence re-silences cocaine-generated synapses in the NAcSh, a dynamic that contributes to the destabilization of cue-cocaine associative memories (22, 30, 60). To determine whether astrocytic mGluR5 regulates this process, we expressed mGluR5-sh or control virus in NAcSh astrocytes ∼3 weeks after cocaine self-administration, mirroring the maintenance experiments. On abstinence day 45 (day 51; **Figure. 5A**), mice were placed in the operant chamber for 10 min, during which lever presses triggered cue presentation without cocaine delivery. NAcSh slices were prepared ∼10 min after cue re-exposure to assess silent synapse levels.

**Figure 5.**
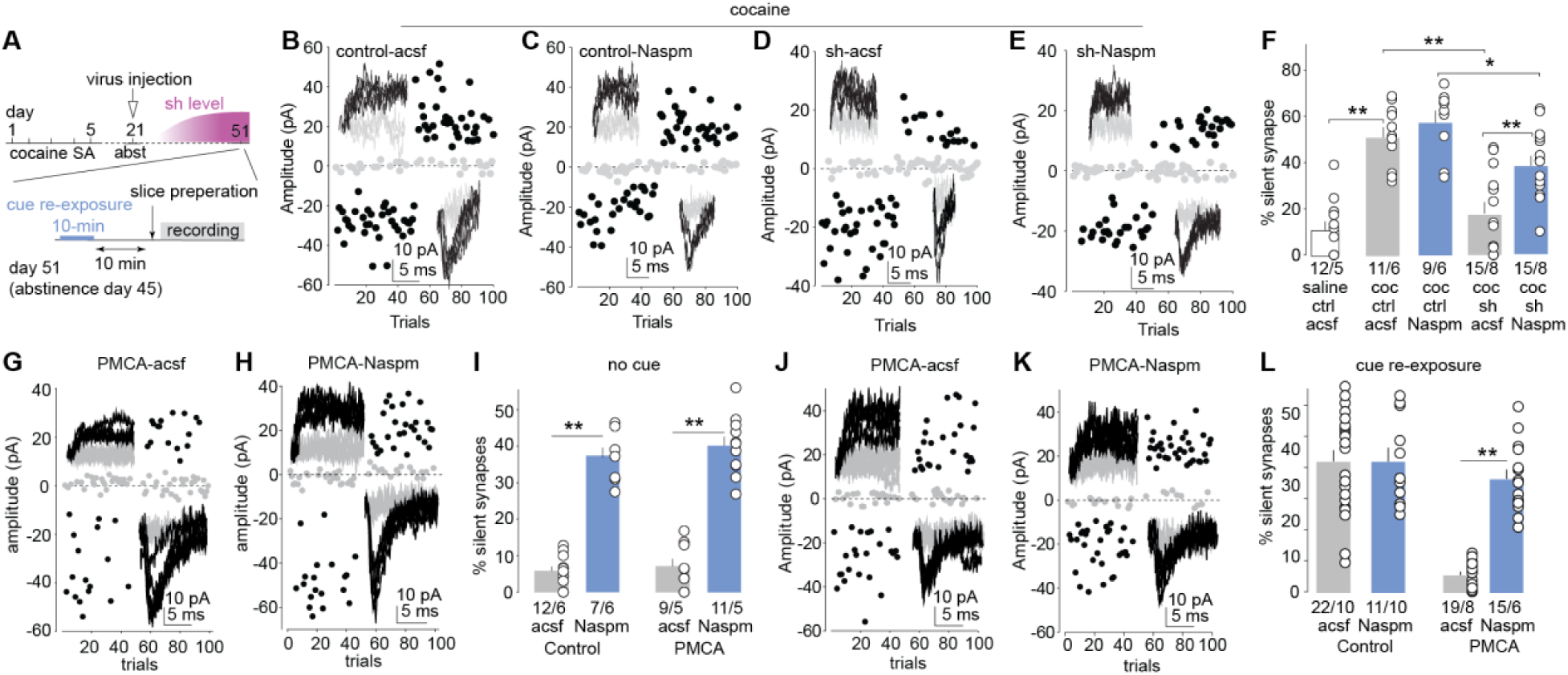
Astrocytic mGluR5 mediates cue re-exposure-induced re-silencing of cocaine-generated synapses. **A** Experimental timeline showing cocaine self-administration (days 1-5), virus injection (day 21), abstinence (days 6-51), 10-min cue re-exposure (day 51, abstinence day 45), and NAcSh slice preparation for recording after cue re-exposure. Pink shading indicating the period and intensity of presumed mGluR5-sh expression. **B-F** Example minimal stimulation recordings from control slices in aCSF (**B**), control slices in Naspm (**C**), mGluR5-sh slices in acsf (**D**), and mGluR5-sh slices in Naspm (**E**), all from cocaine mice. **F** Summary showing cue re-exposure increased % of silent synapses in control slices and perfusion of Naspm did not further affect silent synapse level, while this cue re-exposure-induced synapse re-silencing was prevented in mGluR5-sh slices, in which Naspm partially restored silent synapse levels (in %: saline-control-aCSF, 11.1 ± 3.6, n/m = 12/5; cocaine-control-aCSF, 51.3 ± 3.99, n/m = 11/6; cocaine-control-Naspm, 57.6 ± 4.8, n/m = 9/6; cocaine-sh-aCSF, 18.4 ± 4.5, n/m = 15/8; cocaine-sh-Naspm, 39.0 ± 3.9, n/m = 15/8; F_4, 57_ = 21.4, p < 0.01, one-way ANOVA; p < 0.01 saline-control-aCSF cocaine-control-aCSF, p = 0.04 cocaine-control-Naspm vs cocaine-sh-Naspm, p < 0.01 cocaine-sh-aCSF vs cocaine-sh-Naspm, p < 0.01 cocaine-control-aCSF vs cocaine-sh-aCSF, Bonferroni post-tests). **G,H** Example minimal stimulation recordings from control PMCA-expressing slices perfused by acsf (**G**) or Naspm (**H**) in cocaine mice without abstinence day 45 cue re-exposure. **I** Summary showing that, on abstinence day 45 without cue re-exposure, Naspm restored high silent synapse levels in both control and PMCA slices (in %: control-aCSF, 6.0 ± 1.2, n/m = 12/6; control-Naspm, 38.9 ± 2.8, n = 7/6; PMCA-aCSF, 7.3 ± 2.1, n = 9/5; PMCA-Naspm, 41.2 ± 2.5, n = 11/5, F_3,35_ = 82.0, p < 0.01, one-way ANOVA; p < 0.01 control-aCSF vs control Naspm, p < 0.01 PMCA-aCSF vs pMCA-Naspm, Bonferroni post-tests). **J,K** Example minimal stimulation recordings from PMCA slices perfused by acsf (**J**) or Naspm (**K**) in cocaine mice with abstinence day 45 cue re-exposure. **L** Summary showing that cue re-exposure increased silent synapses levels in control slices without additional increase upon Naspm perfusion, but failed to change silent synapse levels in PMCA slices, in which Naspm perfusion restored high levels of silent synapses (In %: control-aCSF, 36.6 ± 3.0, n/m = 22/10; control-Naspm, 36.6 ± 3.8, n = 11/10; PMCA-aCSF, 4.8 ± 0.8, n = 19/8; PMCA-Naspm, 31.7 ± 2.6, n = 15/6, F_3,63_ = 37.2, p < 0.01, one-way ANOVA; p > 0.99 control-aCSF vs control Naspm, p < 0.01 PMCA-aCSF vs pMCA-Naspm, Bonferroni post-tests). *p<0.05; **p<0.01.

Cue re-exposure did not alter silent synapse levels in saline control mice, confirming that re-exposure, per se, does not generate silent synapses (**Figure. 5B-F; S-5**). Consistent with previous results (30), cue re-exposure increased silent synapses levels in cocaine mice without mGluR5-sh (**Figure. 5F**). Subsequent Naspm perfusion produced no further increases, indicating that the elevated silent synapses reflect a re-silencing of mature, CP-AMPAR-containing synapses rather than de novo generation (**Figure. 5F**). In cocaine mice expressing mGluR5-sh, cue re-exposure failed to increase silent synapse levels (**Figure. 5F**). Critically, Naspm perfusion increased silent synapse levels in these mice, suggesting that a portion of cocaine-generated synapses were still preserved but did not undergo cue re-exposure-induced re-silencing (**Figure. 5F**). These results establish that astrocytic mGluR5 is required for cue-induced dynamics of cocaine-generated synapses during memory retrieval.

To examine whether Ca^2+^ signaling mediates this effect, we expressed hPMCA2w/b (PMCA), a modified plasma membrane Ca^2+^ ATPase that constitutively extrudes cytosolic Ca^2+^ and suppresses Ca^2+^-dependent astrocytic activity (10, 61, 62), in NAcSh astrocytes ∼3 weeks after cocaine self-administration (**Figure. 5A**). In the absence of cue re-exposure, MSNs adjacent to PMCA-expressing astrocytes showed low basal silent synapse levels that were restored by Naspm perfusion, comparable to controls, indicating that PMCA expression does not disrupt synapse maintenance during abstinence (**Figure. 5G-I; S-5**). Following cue re-exposure, MSNs adjacent to control astrocytes showed the expected increase (30) in silent synapse levels with no further Naspm-induced changes, confirming cue-induced re-silencing (**Figure. 5J-L**). In contrast, cue re-exposure failed to increase silent synapse levels in MSNs adjacent to PMCA-expressing astrocytes, with Naspm perfusion restoring high silent synapse levels and ruling out synapse loss as an explanation (**Figure. 5L**). These results establish that cue re-exposure-induced synapse re-silencing requires astrocytic Ca²⁺ signaling downstream of mGluR5.

Together, these findings establish that astrocytic mGluR5-Ca^2+^ signaling is required for cue-induced re-silencing of cocaine-generated synapses, a critical process in the destabilization and reconsolidation of cue-cocaine memories after retrieval.

### Astrocytic mGluR5 knockdown attenuates cue-induced cocaine seeking

The cellular results above established that astrocytic mGluR5 regulates cocaine-generated synapses in NAcSh at all three phases of circuit remodeling. To determine whether these synaptic effects translate to cocaine-seeking behavior, we performed two complementary experiments targeting mGluR5 knockdown at different phases: an early knockdown prior to cocaine self-administration to target silent synapse generation, and a late knockdown during abstinence to target maintenance and synapse re-silencing.

In the early knockdown experiment, mGluR5-sh or control virus was injected bilaterally into the NAcSh 4 weeks before cocaine self-administration, and cue-induced cocaine seeking was assessed on abstinence day 45 (day 51; **Figure. 6A**). Control and mGluR5-sh mice acquired cocaine self-administration comparably, confirming that astrocytic mGluR5 knockdown did not impair basic operant learning and cocaine intake (**Figure. 6B,C**). It should be noted that while we did not directly test whether mGluR5-sh non-specifically disrupted operant responding or activity levels, inactive lever responding during all sessions did not differ between groups (Figure S6c) and we did not observe differences in general activity between cohorts. During the seeking test, cocaine mice without mGluR5-sh showed higher cue-induced lever pressing compared to saline mice, while this behavior was attenuated in mGluR5-sh mice (**Figure. 6D**). Thus, disrupting astrocytic mGluR5 prior to cocaine experience and, thereby, preventing silent synapse generation, reduced cue-induced cocaine seeking after abstinence.

**Figure 6.**
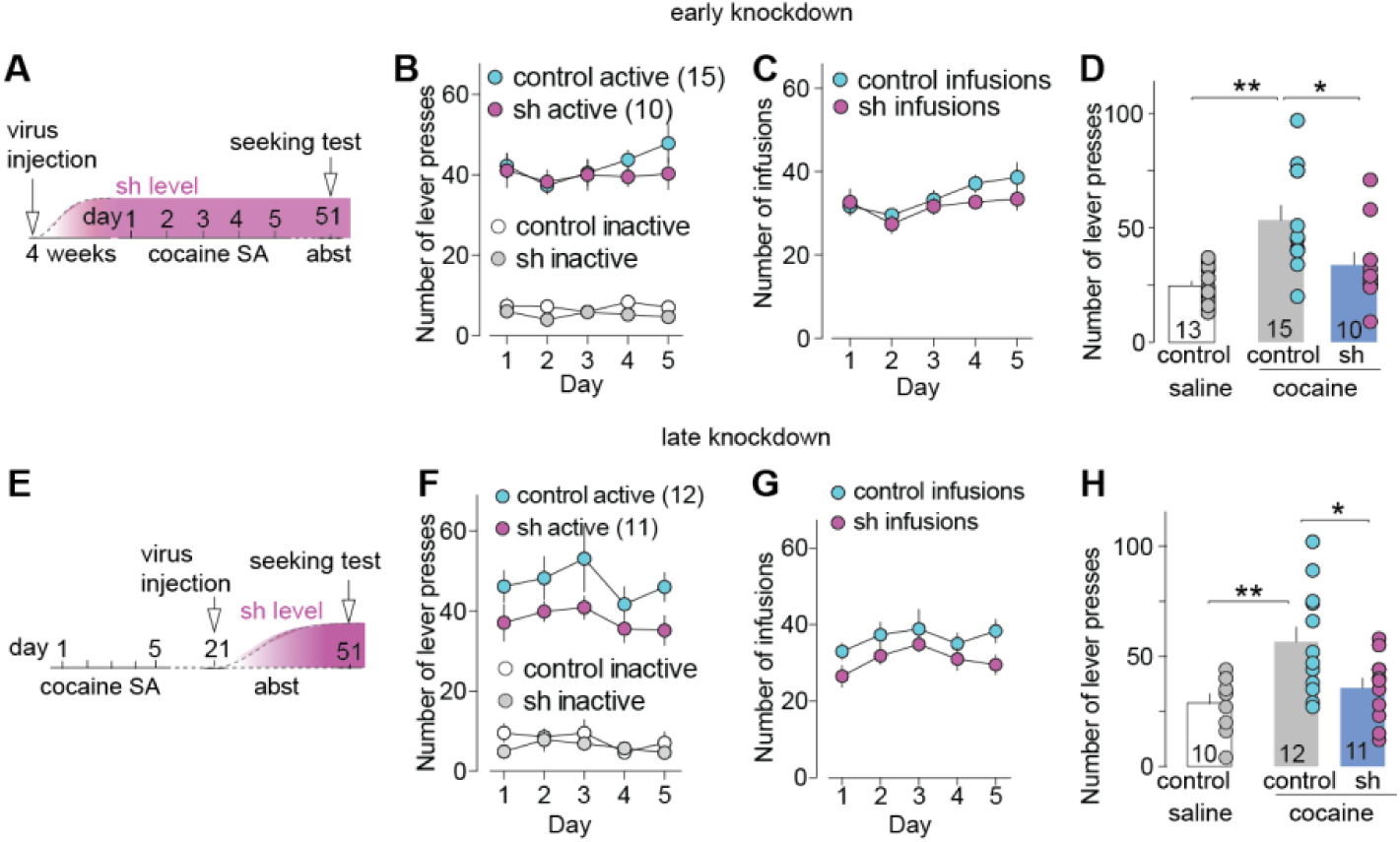
Astrocytic mGluR5 knockdown attenuates cue-induced cocaine seeking. **A** Experimental timeline for the early knockdown experiment, showing virus injection 4 weeks before cocaine self-administration, followed by abstinence and a cue-induced seeking test on day 51. **B,C** Summaries of active versus inactive lever presses (**B**) and cocaine infusions (**C**) across 5-day self-administration, showing comparable cocaine responses between control and mGluR5-sh mice (Number of active lever presses: cocaine-control, 42.1 ± 1.7; cocaine-sh, 39.8 ± 0.4; F_2.4,54.7_ = 0.8, p = 0.4; Two-way ANOVA Group x Day. Number of inactive lever presses: cocaine-control, 7.2 ± 0.4; cocaine-sh, 5.2 ± 0.4; F_1.6,38.6_ = 0.5, p = 0.6; Two-way ANOVA Group x Day). **D** Summary showing attenuated cocaine seeking in mice with early mGluR5 knockdown (Number of active lever presses: saline-control, 24.7 ± 2.3, n = 13; cocaine-control, 51.5 ± 5.5, n = 15; cocaine-sh, 33.8 ± 5.6, n = 10; F_2,35_ = 9.1, p < 0.01, one-way ANOVA; p < 0.01 saline-control vs cocaine-control, p = 0.04 cocaine-control vs cocaine-sh, Bonferroni posttests). **E** Experimental timeline for the late knockdown experiment, showing completion of cocaine self-administration on day 5, followed by virus injection, and abstinence. **F,G** Summaries of active versus inactive lever presses (**F**) and cocaine infusions (**G**) across 5 days of self-administration, showing comparable cocaine responses between control and mGluR5-sh mice (Number of active presses: cocaine-control, 41.67 ± 1.9; cocaine-sh, 37.7 ± 1.2; F_3,62.8_ = 0.2, p = 0.9; Two-way ANOVA Group x Day. Number of inactive lever presses: cocaine-control, 7.9 ± 0.9; cocaine-sh, 6 ± 0.6; F_3,63.5_ = 0.3, p = 0.8; Two-way ANOVA Group x Day). **H** Summary showing attenuated cocaine seeking in mice with late mGluR5 knockdown (numbers of lever presses: saline-control, 28.9 ± 3.9, n = 10; cocaine-control, 56.5 ± 7.1, n = 12; cocaine-sh, 35.7 ± 4.5, n = 11; *F*_2,30_ = 6.8, p < 0.01, one-way ANOVA; p < 0.01 saline-control vs cocaine-control, p = 0.03 cocaine-control vs cocaine-sh, Bonferroni posttests). *p<0.05; **p<0.01.

In the late knockdown experiment, mGluR5-sh or control virus was injected into the NAcSh ∼3 weeks after cocaine self-administration to allow unhindered silent synapse generation and maturation (**Figure. 6E**). Cocaine self-administration acquisition was again comparable between groups (**Figure. 6F,G**; **S-6**). During the seeking test, cue-induced lever pressing was attenuated in mGluR5-sh mice compared to controls (**Figure. 6H**). Thus, disrupting astrocytic mGluR during abstinence, which impaired synapse maintenance and cue-induced re-silencing, was sufficient to reduce cocaine seeking.

Together, these results demonstrate that astrocytic mGluR5 signaling is required for both the establishment and expression of cue-induced cocaine seeking, demonstrating that its multi-stage regulation of NAcSh circuit remodeling has direct behavioral consequences.

## Discussion

The present study establishes astrocytic mGluR5 as a previously unrecognized but essential regulator of cocaine-induced circuit remodeling in the NAcSh. By showing that astrocytic mGluR5 regulates each of the three distinct phases of silent synapse regulation, namely generation during cocaine self-administration, maintenance during abstinence, and re-silencing upon cue re-exposure, these findings recast astrocytic mGluR5 as an active, multi-stage participant in the synaptic encoding and expression of cocaine-associated memories.

### Astrocytic mGluR5 in the adult NAcSh

Strong empirical evidence shows that mGluR5 expression in hippocampal and cortical astrocytes becomes undetectable after postnatal week 3, leading to the prevailing view that mGluR5-mediated effects in the adult brain are predominantly neuronal (4–6). Our snRNA-seq results challenge this view specifically in the NAcSh, where *Grm5* transcripts were detectable in astrocytes and upregulated by cocaine self-administration (21) (**Figure. 1**). This is consistent with an emerging principle that the physiological relevance of astrocytic mGluR5 depends more on receptor sensitivity and coupling efficiency than on absolute expression levels (1, 19, 20). Supporting this, deletion of astrocytic mGluR5 in the hippocampus recapitulated anxious-like behaviors, social deficits, and impaired long-term recognition memory, confirming the biological relevance of astrocytic mGluR5 during adulthood (63). Our findings extend this emerging picture to the NAcSh and to the context of drug experience, demonstrating that astrocytic mGluR5 is not only required for cocaine-induced synaptogenesis but also upregulated by cocaine experience, potentially creating a feed-forward loop in which greater receptor expression amplifies astrocytic responsiveness to the heightened glutamate signaling that accompanies cocaine use.

The brain region specificity of astrocytic mGluR5 expression is an important consideration. While hippocampal and cortical astrocytes show marked developmental downregulation, NAcSh astrocytes respond to mGluR5 activation with Ca²⁺ oscillations that drive Ca²⁺-dependent gliotransmitter release, with glial-derived glutamate selectively activating GluN2B-containing NMDA receptors on MSNs (64). This early observation suggests that astrocytic mGluR5 in the NAcSh may have been maintained at functional levels after development, possibly reflecting the unique demands of this circuit for glutamatergic regulation. Furthermore, transient re-expression of astrocytic mGluR5 in the context of chronic pain drives lasting circuit remodeling, demonstrating that dynamic regulation of astrocytic mGluR5 in somatosensory cortex can define subsequent persistent brain functions (20). Our data suggest that cocaine experience may similarly induce a consequential upregulation of astrocytic mGluR5 that leaves a lasting imprint on NAcSh circuit connectivity.

### Mechanisms for astrocytic mGluR5-mediated synaptic regulation

Our results show that astrocytic mGluR5 signaling regulates three distinct phases of cocaine-specific synapses in the NAcSh: generation during cocaine self-administration, maintenance across abstinence, and re-silencing upon memory retrieval. These phasic regulations likely involve different downstream effectors or cooperative interactions with other receptor systems.

For synaptogenesis, converging evidence connects mGluR5 to the PLC-Ca²⁺-synaptogenic factor pathway. As a G_q_-coupled GPCR, astrocytic mGluR5 activation elevates intracellular Ca²⁺ (**Figure. 2**), and depletion of astrocytic Ca²⁺ by PMCA prevents cocaine-induced silent synapse generation (10), establishing an essential role for astrocytic Ca²⁺ signaling. The upregulated PLC pathway genes revealed by snRNA-seq (Fig. 1) may reflect heightened mGluR5-PLC-Ca²⁺ signaling during cocaine self-administration, further amplifying the synaptogenic process. Astrocytic mGluR5 is not the only receptor driving this pathway: cocaine self-administration also upregulates astrocytic dopamine D1 receptor (D1R), another G_q_-PLC-coupled GPCR that elevates Ca²⁺ in NAc astrocytes upon activation, and knockdown of astrocytic D1R similarly attenuates cocaine-induced silent synapse generation (14). Together, mGluR5, D1R, and likely other astrocytic G_q_-coupled receptors may converge on the PLC-Ca²⁺ pathway to direct synaptogenic signaling. Downstream effectors include synaptogenic secreted factors such as Sparcl1 (Hevin) and thrombospondin-2. Hevin promotes excitatory synapse formation by bridging presynaptic neurexins and postsynaptic neuroligins, and thrombospondins act on their neuronal receptor α2δ-1 to drive spinogenesis and generation of NMDAR-enriched, AMPAR-silent glutamatergic synapses (65–67).

For synapse maintenance, because astrocytic mGluR5 activation promotes the Ca²⁺-dependent GLT-1 transcription and release of gliotransmitters, such as the NMDAR-co-agonist D-serine, it is possible that tonic astrocytic mGluR5 activity during abstinence maintains the perisynaptic glutamate environment permissive for synapse stability (64, 68–70). Additionally, our snRNA-seq data show cocaine-induced downregulation of Srgap3, which negatively regulates Rho-GTPase-dependent cytoskeletal remodeling and astrocyte perisynaptic motility, and Ephb1, which negatively regulates spine formation and stability (71–74). Decreased expression of Srgap 3 and Ephb1 are consistent with findings that astrocytic mGluR5 regulates the structural stability of perisynaptic processes to enable morphological adaptations during learning (75, 76). Furthermore, expression of mGluR5-sh (**Figure. 4F**) but not PMCA (**Figure. 5I**) decreased the level of Naspm-recovered silent synapses during abstinence, suggesting a possible involvement of Ca^2+^-independent astrocytic mGluR5 signaling in synapse maintenance.

The mechanistic basis of astrocytic mGluR5-mediated re-silencing may also engage the Gq-PLC-Ca²⁺ pathway. Upon cue re-exposure, elevated afferent glutamate release onto NAcSh MSNs would activate perisynaptic astrocytic mGluR5, triggering gliotransmitter release that activates extrasynaptic neuronal mGluRs to drive AMPAR endocytosis through an mGluR-LTD-like mechanism (64, 77–80). Thus, the same astrocytic signaling pathway that drives synapse generation may subsequently mediate synapse destabilization during memory retrieval, providing a parsimonious mechanism for coupling memory formation and destabilization through a common astrocytic node. Notably, cocaine self-administration also increases expression of Sparc and other synapse-destabilizing factors (**Figure. 1**). Sparc counteracts Sparcl1 to destabilize pre- and postsynaptic connections (54, 81). The simultaneous upregulation of both pro- and counter-synaptogenic factors suggests an increased capacity of NAcSh astrocytes to bidirectionally regulate synaptic dynamics.

### Neuronal versus astrocytic mGluR5 in SUD

Systemic or intra-NAc administration of the mGluR5 antagonist MPEP dose-dependently reduces cocaine self-administration and cocaine-induced reinstatement of drug-seeking behavior, effects largely attributed to neuronal mGluR5 (16–18, 82). Our data raise the possibility that astrocytic mGluR5 contributes as well, given the pro-seeking cellular effects of NAcSh astrocytic mGluR5 established in the knockdown experiments (**Figure. 6**). This is not to suggest that neuronal mGluR5 is unimportant. Selective knockdown of mGluR5 in D1R-expressing neurons impairs reinstatement of cocaine-seeking induced by cocaine-paired stimuli, establishing a clear neuronal contribution (83). Rather, our findings suggest that neuronal and astrocytic mGluR5 may operate in parallel or in series to regulate cocaine-seeking behavior through distinct synaptic mechanisms. Cocaine self-administration impairs mGluR5-dependent LTD in the NAc, associated with a reduction in surface mGluR5 expression, suggesting that neuronal mGluR5 function is progressively compromised by cocaine experience (84, 85). The simultaneous upregulation of astrocytic mGluR5 that we observed may therefore represent a compensatory or consequential shift in mGluR5 signaling in response to cocaine self-administration.

The glutamate homeostasis hypothesis of SUD provides an important framework for contextualizing our findings (86, 87). Cocaine exposure downregulates GLT-1 and impairs clearance of synaptic glutamate, facilitating spillover to perisynaptic regions and establishing inter-synaptic crosstalk (86, 88–90). Consistent with this, administration of mGluR5 antagonists decreases cocaine seeking after abstinence (16, 82), an effect now potentially attributable in part to blockade of astrocytic mGluR5. Our snRNA-seq data showing Slc1a2/GLT-1 downregulation in cocaine-exposed NAcSh astrocytes directly corroborate this framework and suggest a mechanism by which cocaine experience activates astrocytic mGluR5: by reducing GLT-1-mediated glutamate clearance, cocaine elevates perisynaptic glutamate concentrations that activate astrocytic mGluR5, which in turn drives synaptogenic signaling. This creates a self-amplifying loop in which cocaine impairs glutamate clearance, activating astrocytic mGluR5, which promotes silent synapse generation, encoding the cue-cocaine memory that drives future cocaine seeking. The upregulation of *Grm5* itself following cocaine experience adds a further amplification layer, ensuring that subsequent glutamate signals engage more astrocytic mGluR5 than was present before cocaine exposure.

It is important to point out that the synaptogenic and regulatory effects of astrocytic mGluR signaling require intensive neuron-astrocyte interaction, which remain to be elucidated. Experiencing other drugs of abuse, such as nicotine and opioids, also generates silent synapses. It is also important for future studies to examine whether the effects of astrocytic mGluR signaling characterized in cocaine use could be extended to drugs of different classes.

### Concluding remarks

In summary, our findings establish that mGluR5 in NAcSh astrocytes is not merely residual developmental expression, but rather a functionally significant signaling component regulated by cocaine experience. These findings position astrocyte-neuron communication through mGluR5 as a new dimension of the glutamatergic mechanisms underlying cocaine seeking and open avenues for targeting astrocytic signaling in the treatment of SUD.

## Acknowledgements and Disclosures

The authors’ work was partially supported by NIH grants DA056213 (AKZ), DA014133 (EJN), DA023206 (YD), DA060868 (YD), and DA040620 (EJN,YD), DA058278 (CW). Cocaine was provided by the NIH NIDA drug supply program.

AKZ, SY, JW, WC, ZC, ZX, LJ, XQ, PR, CW, EJN, OMS, and YD designed the experiments and analyses and wrote the manuscript. AKZ, SY, JW, WC, ZC, AK, ZX, ML, LJ, XQ, PR, and QL performed experiments and data analysis.

The authors have no financial disclosures or conflicts of interest to report.

Human-written text was edited with Claude (Anthropic). The authors reviewed all output and take full responsibility for the content of the manuscript. No AI was used in the generation of research data, data presentation or figure visualization.

---

**Figure S3.**
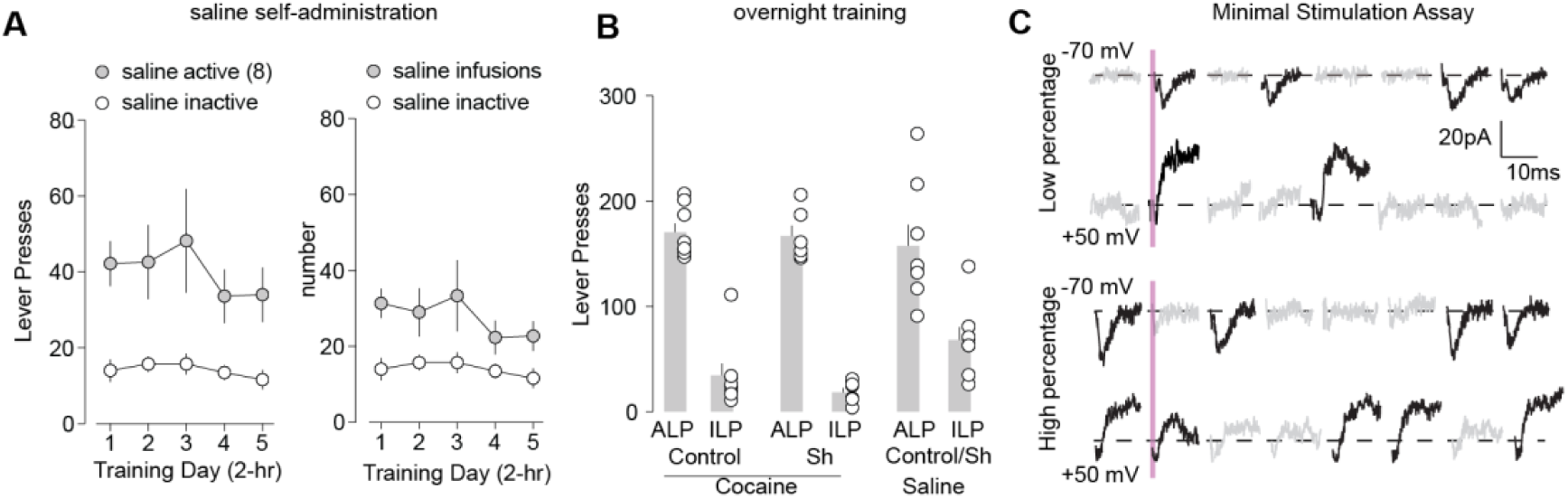
Summary of saline self-administration results supplementary to Figure 3. **A** Summary showing saline self-administration results of saline-trained mice used in Figure 3K. **B** Summary of overnight training results for mice used in Figure 3K. **C** Descriptive illustration of the minimal stimulation assay with successes (black) and failures (grey) at positive (+50mV) and negative (-70mV) holding potentials.

**Figure S4.**
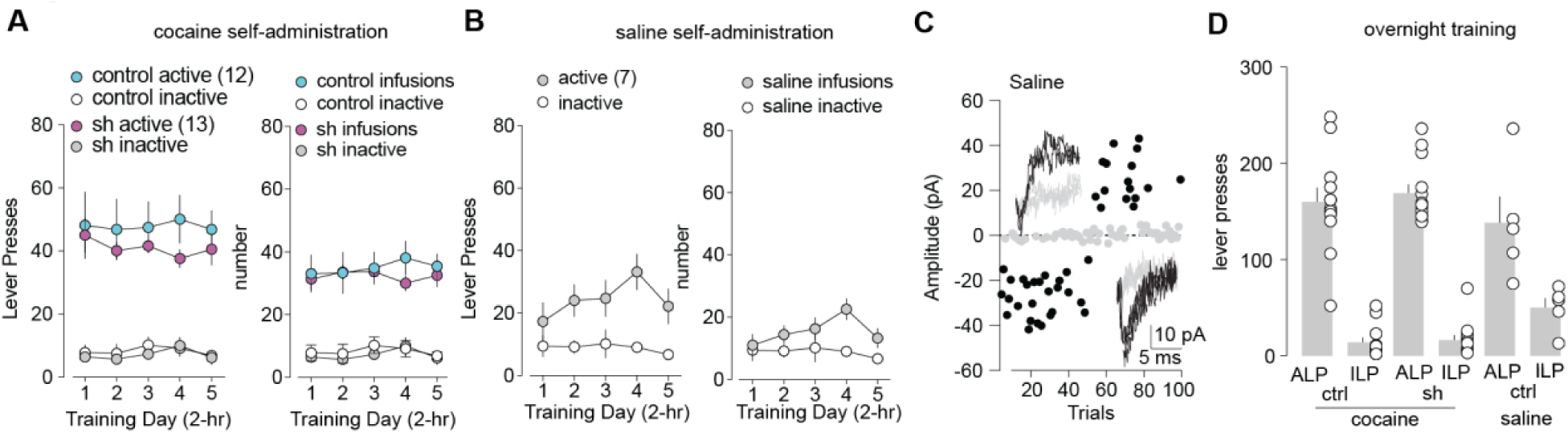
Supplementary results for data presented in Figure 4. **A** Summary of cocaine self-administration results of mice used for data collection in Figure 4**. B** Summary of saline self-administration results of mice used for data collection in Figure 4. **C** Example minimal stimulation recording from a saline self-administration mouse. **D** Summary of overnight training results for mice used in Figure 4F.

**Figure S5.**
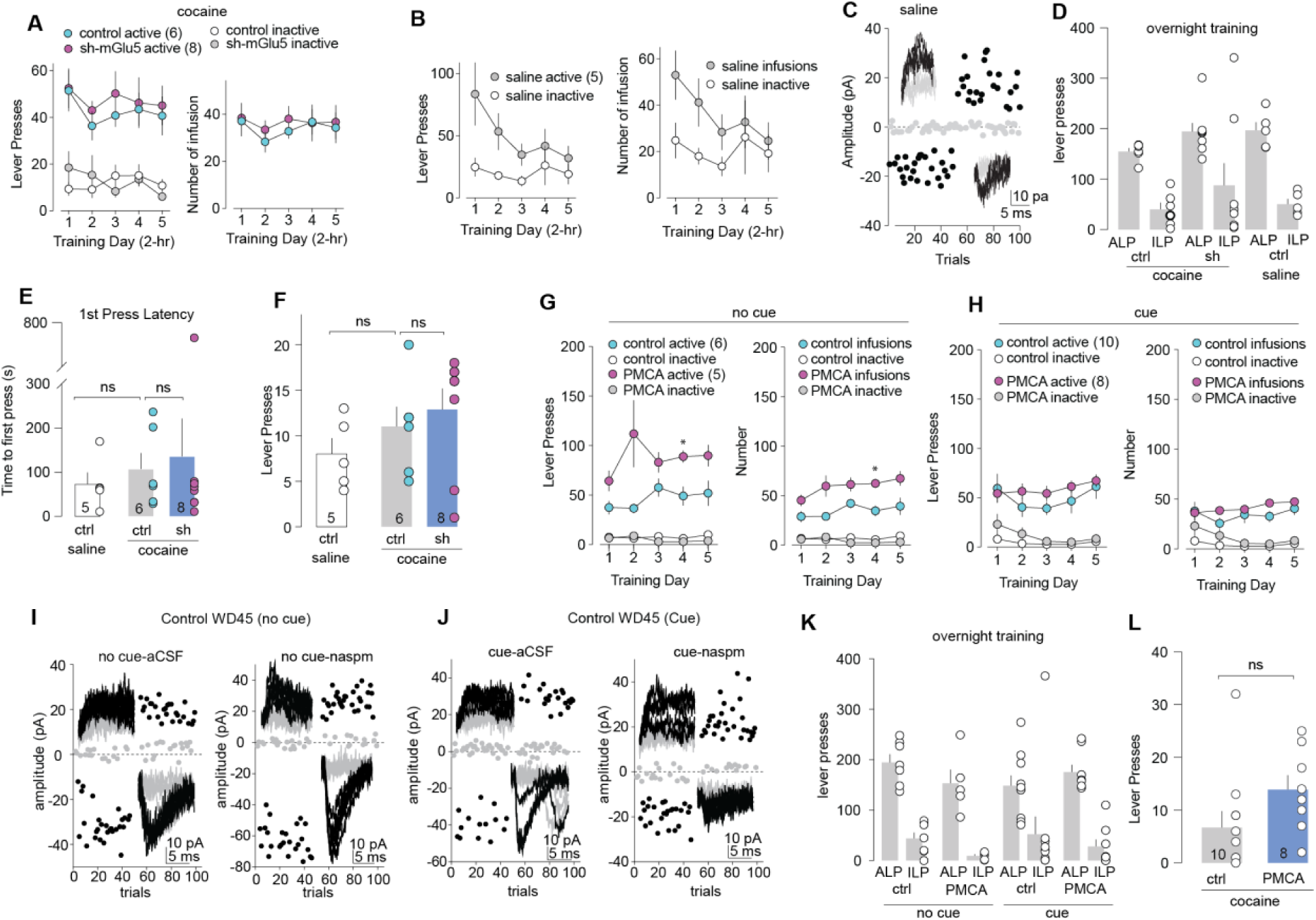
Supplementary results for Figure 5. **A,B** Summaries of cocaine (**A**) and saline (**B**) self-administration data in mice used for data collection in Figure 5F. **C** Example minimal stimulation recordings from control slices in a saline mouse. **D** Summary of overnight training results from mice used in Figure 5F. **E** Summary of latency to first lever press from mice in Figure 5F (saline-control, 73.36 ± 26; cocaine-control, 107.1 ± 36.43; cocaine-shRNA, 135.7 ± 85.6; F_2,16_ = 0.2, p = 0.3; One-way ANOVA). **F** Summary of active lever presses during the 10-min cue re-exposure from saline, control, and mGluR5-sh mice used in Figure 5F (saline-control, 8 ± 1.7; cocaine-control, 11.0 ± 2.2; cocaine-sh, 12.88 ± 2.3; F_2,16_ = 1.2, p = 0.3; One-way ANOVA) **G,H** Summary of cocaine self-administration results in mice with (**G**) or without (**H**) cue re-exposure from mice used for data collection in Figure 5I,L. **I,J** Example minimal stimulation recordings from control slices perfused by acsf (left) or Naspm (right) in mice without (**I**) or with (**J)** cue re-exposure used in Figure 5I,L. **K** Summary of overnight training results from mice used in Figure 5I,L. **L** Active lever presses from mice used in Figure 5L (cocaine-control=6.7 ± 3.1; cocaine-PMCA = 13.9 ± 2.7; t(16) = 1.7, p = 0.1; Unpaired t-test with Welch’s correction). ^ns^p>0.05.

**Figure S6.**
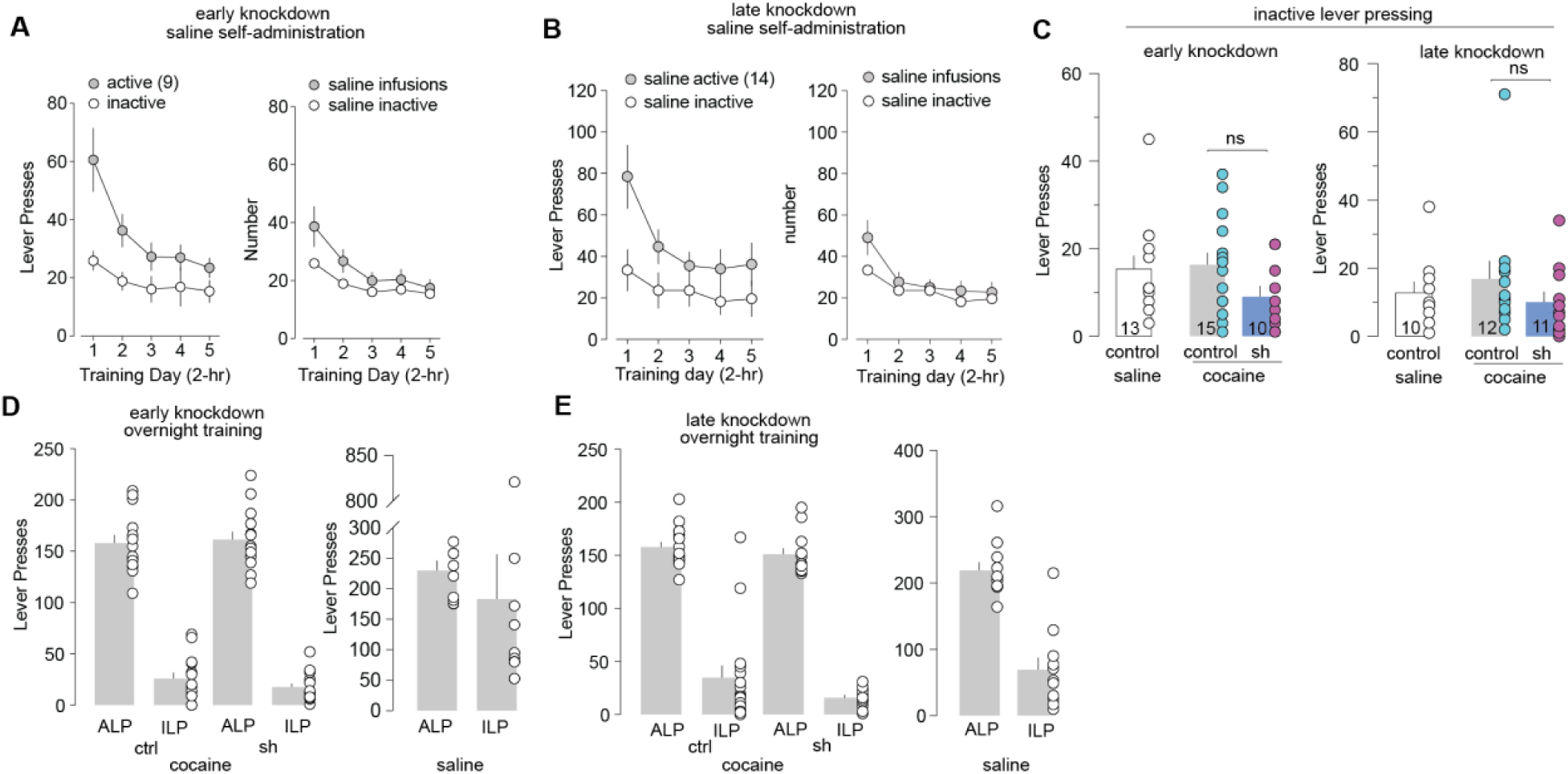
Supplementary results for Figure 6. **A,B** Summaries of saline self-administration in mice with early (**A**) or late (**B**) mGluR5 knockdown. **C** Summary showing no difference in inactive lever pressing from mice used in Figure 6D,H (Early knockdown inactive lever presses: saline-control, 15.4 ± 3.0; cocaine-control, 16.3 ± 2.8; cocaine-sh, 9.1 ± 2.4; F_2,35_ = 1.7, p = 0.2; One-way ANOVA. Late knockdown inactive lever presses: saline-control, 12.8 ± 3.3; cocaine-control, 16.9 ± 5.2; cocaine-sh, 10.1 ± 3.1, F_2,30_ = 0.7, p = 0.5; One-way ANOVA; ^ns^p>0.05. **D,E** Overnight training results for mice in Figure 6D (**D**) and Figure 6H (**E**).

**Table S1:**
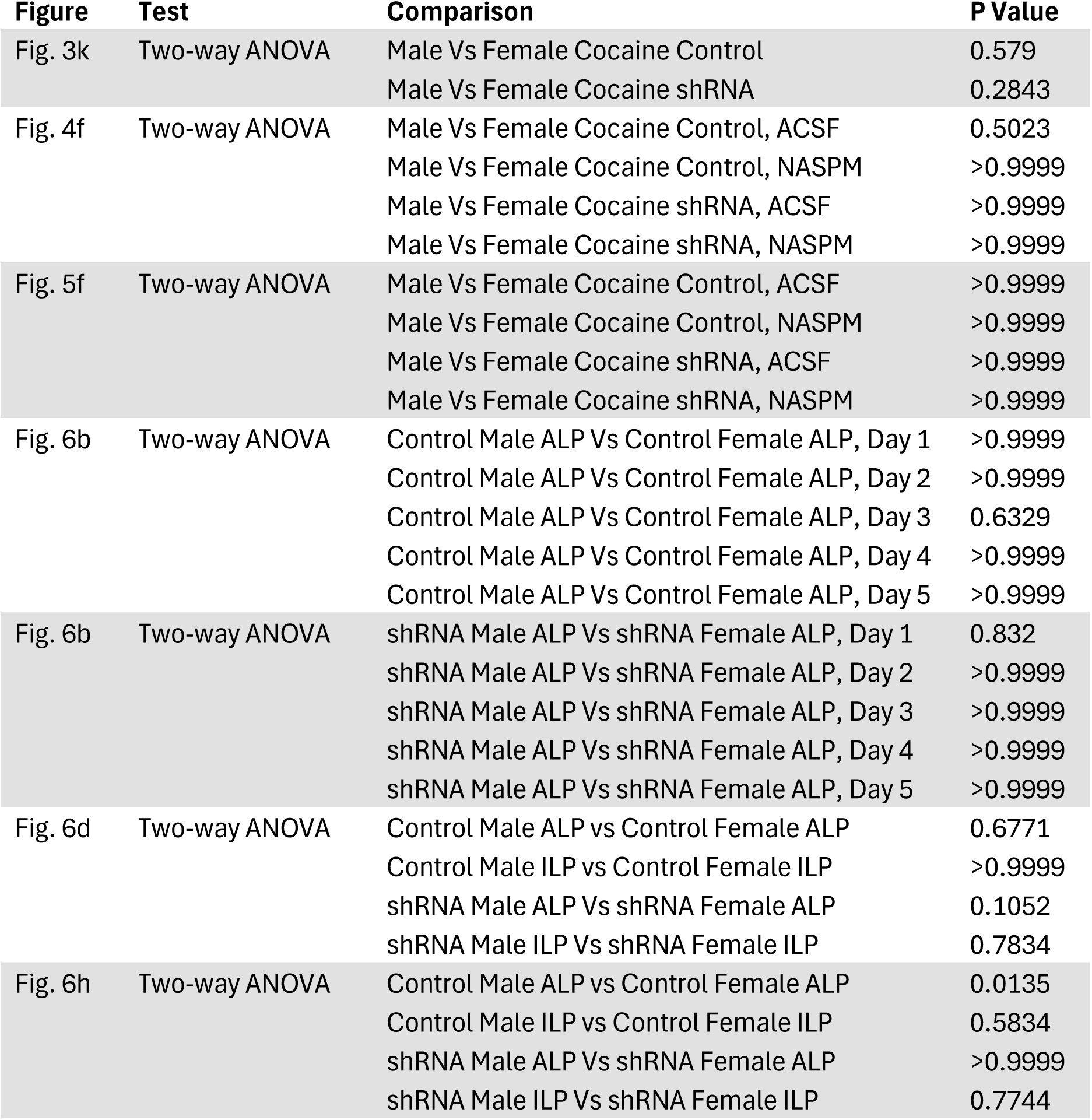

| **Figure** | **Test** | **Comparison** | **P Value** |
|---|---|---|---|
| Fig. 3k | Two-way ANOVA | Male Vs Female Cocaine Control | 0.579 |
|  |  | Male Vs Female Cocaine shRNA | 0.2843 |
| Fig. 4f | Two-way ANOVA | Male Vs Female Cocaine Control, ACSF | 0.5023 |
|  |  | Male Vs Female Cocaine Control, NASPM | >0.9999 |
|  |  | Male Vs Female Cocaine shRNA, ACSF | >0.9999 |
|  |  | Male Vs Female Cocaine shRNA, NASPM | >0.9999 |
| Fig. 5f | Two-way ANOVA | Male Vs Female Cocaine Control, ACSF | >0.9999 |
|  |  | Male Vs Female Cocaine Control, NASPM | >0.9999 |
|  |  | Male Vs Female Cocaine shRNA, ACSF | >0.9999 |
|  |  | Male Vs Female Cocaine shRNA, NASPM | >0.9999 |
| Fig. 6b | Two-way ANOVA | Control Male ALP Vs Control Female ALP, Day 1 | >0.9999 |
|  |  | Control Male ALP Vs Control Female ALP, Day 2 | >0.9999 |
|  |  | Control Male ALP Vs Control Female ALP, Day 3 | 0.6329 |
|  |  | Control Male ALP Vs Control Female ALP, Day 4 | >0.9999 |
|  |  | Control Male ALP Vs Control Female ALP, Day 5 | >0.9999 |
| Fig. 6b | Two-way ANOVA | shRNA Male ALP Vs shRNA Female ALP, Day 1 | 0.832 |
|  |  | shRNA Male ALP Vs shRNA Female ALP, Day 2 | >0.9999 |
|  |  | shRNA Male ALP Vs shRNA Female ALP, Day 3 | >0.9999 |
|  |  | shRNA Male ALP Vs shRNA Female ALP, Day 4 | >0.9999 |
|  |  | shRNA Male ALP Vs shRNA Female ALP, Day 5 | >0.9999 |
| Fig. 6d | Two-way ANOVA | Control Male ALP vs Control Female ALP | 0.6771 |
|  |  | Control Male ILP vs Control Female ILP | >0.9999 |
|  |  | shRNA Male ALP Vs shRNA Female ALP | 0.1052 |
|  |  | shRNA Male ILP Vs shRNA Female ILP | 0.7834 |
| Fig. 6h | Two-way ANOVA | Control Male ALP vs Control Female ALP | 0.0135 |
|  |  | Control Male ILP vs Control Female ILP | 0.5834 |
|  |  | shRNA Male ALP Vs shRNA Female ALP | >0.9999 |
|  |  | shRNA Male ILP Vs shRNA Female ILP | 0.7744 |

## References

1. Panatier A, Vallee J, Haber M, Murai KK, Lacaille JC, Robitaille R (2011): Astrocytes are endogenous regulators of basal transmission at central synapses. Cell. 146:785–798.

2. Zinsmaier AK, Nestler EJ, Dong Y (2025): Astrocytic G Protein-Coupled Receptors in Drug Addiction. Engineering (Beijing). 44:256–265.

3. Araque A, Parpura V, Sanzgiri RP, Haydon PG (1999): Tripartite synapses: glia, the unacknowledged partner. Trends Neurosci. 22:208–215.

4. Sun W, McConnell E, Pare JF, Xu Q, Chen M, Peng W, et al. (2013): Glutamate-dependent neuroglial calcium signaling differs between young and adult brain. Science. 339:197–200.

5. Cai Z, Schools GP, Kimelberg HK (2000): Metabotropic glutamate receptors in acutely isolated hippocampal astrocytes: developmental changes of mGluR5 mRNA and functional expression. Glia. 29:70–80.

6. Cahoy JD, Emery B, Kaushal A, Foo LC, Zamanian JL, Christopherson KS, et al. (2008): A transcriptome database for astrocytes, neurons, and oligodendrocytes: a new resource for understanding brain development and function. J Neurosci. 28:264–278.

7. Wolf ME (2025): Targeting Neuroplasticity in Substance Use Disorders: Implications for Therapeutics. Annu Rev Pharmacol Toxicol. 65:259–280.

8. Volkow ND, Koob GF, McLellan AT (2016): Neurobiologic Advances from the Brain Disease Model of Addiction. N Engl J Med. 374:363–371.

9. Zinsmaier AK, Dong Y, Huang YH (2022): Cocaine-induced projection-specific and cell type-specific adaptations in the nucleus accumbens. Mol Psychiatry. 27:669–686.

10. Wang J, Li KL, Shukla A, Beroun A, Ishikawa M, Huang X, et al. (2021): Cocaine Triggers Astrocyte-Mediated Synaptogenesis. Biol Psychiatry. 89:386–397.

11. Wang J, Holt LM, Huang HH, Sesack SR, Nestler EJ, Dong Y (2022): Astrocytes in cocaine addiction and beyond. Mol Psychiatry. 27:652–668.

12. Scofield MD, Kalivas PW (2014): Astrocytic dysfunction and addiction: consequences of impaired glutamate homeostasis. Neuroscientist. 20:610–622.

13. Kim R, Healey KL, Sepulveda-Orengo MT, Reissner KJ (2018): Astroglial correlates of neuropsychiatric disease: From astrocytopathy to astrogliosis. Prog Neuropsychopharmacol Biol Psychiatry. 87:126–146.

14. Yan S, Li Q, Wang Y, Chen W, Chen Z, Zinsmaier AK, et al. (2026): Astrocytic D1 Dopamine-Signaling Regulates Synaptic Remodeling and Cocaine Seeking. bioRxiv.

15. Kruyer A, Kalivas PW, Scofield MD (2023): Astrocyte regulation of synaptic signaling in psychiatric disorders. Neuropsychopharmacology. 48:21–36.

16. Li X, Peng XQ, Jordan CJ, Li J, Bi GH, He Y, et al. (2018): mGluR5 antagonism inhibits cocaine reinforcement and relapse by elevation of extracellular glutamate in the nucleus accumbens via a CB1 receptor mechanism. Sci Rep. 8:3686.

17. Kumaresan V, Yuan M, Yee J, Famous KR, Anderson SM, Schmidt HD, et al. (2009): Metabotropic glutamate receptor 5 (mGluR5) antagonists attenuate cocaine priming- and cue-induced reinstatement of cocaine seeking. Behav Brain Res. 202:238–244.

18. Schmidt HD, Kimmey BA, Arreola AC, Pierce RC (2015): Group I metabotropic glutamate receptor-mediated activation of PKC gamma in the nucleus accumbens core promotes the reinstatement of cocaine seeking. Addict Biol. 20:285–296.

19. Umpierre AD, West PJ, White JA, Wilcox KS (2019): Conditional Knock-out of mGluR5 from Astrocytes during Epilepsy Development Impairs High-Frequency Glutamate Uptake. J Neurosci. 39:727–742.

20. Danjo Y, Shigetomi E, Hirayama YJ, Kobayashi K, Ishikawa T, Fukazawa Y, et al. (2022): Transient astrocytic mGluR5 expression drives synaptic plasticity and subsequent chronic pain in mice. J Exp Med. 219.

21. Holt LM, Minier-Toribio A, Futamura R, Browne CJ, Martinez-Rivera FJ, Markovic T, et al. (2025): Astrocytic CREB regulates transcriptomic, neuronal, and behavioral responses to cocaine. Sci Adv. 11:eaea2419.

22. Wright WJ, Dong Y (2021): Silent Synapses in Cocaine-Associated Memory and Beyond. J Neurosci. 41:9275–9285.

23. Kerchner GA, Nicoll RA (2008): Silent synapses and the emergence of a postsynaptic mechanism for LTP. Nature Reviews Neuroscience. 9:813–825.

24. Dong Y, Nestler EJ (2014): The neural rejuvenation hypothesis of cocaine addiction. Trends in pharmacological sciences. 35:374–383.

25. Liao D, Hessler NA, Malinow R (1995): Activation of postsynaptically silent synapses during pairing-induced LTP in CA1 region of hippocampal slice. Nature. 375:400–404.

26. Isaac JT, Nicoll RA, Malenka RC (1995): Evidence for silent synapses: implications for the expression of LTP. Neuron. 15:427–434.

27. Huang YH, Lin Y, Mu P, Lee BR, Brown TE, Wayman G, et al. (2009): In vivo cocaine experience generates silent synapses. Neuron. 63:40–47.

28. Panopoulou M, Schlüter OM (2022): Ca2+-permeable AMPA receptors set the threshold for retrieval of drug memories. Molecular Psychiatry. 27:2868–2878.

29. Lee BR, Ma YY, Huang YH, Wang X, Otaka M, Ishikawa M, et al. (2013): Maturation of silent synapses in amygdala-accumbens projection contributes to incubation of cocaine craving. Nat Neurosci. 16:1644–1651.

30. Wright WJ, Graziane NM, Neumann PA, Hamilton PJ, Cates HM, Fuerst L, et al. (2020): Silent synapses dictate cocaine memory destabilization and reconsolidation. Nat Neurosci. 23:32–46.

31. Dong Y, Nestler EJ (2014): The neural rejuvenation hypothesis of cocaine addiction. Trends Pharmacol Sci. 35:374–383.

32. Chow JJ, Pitts KM, Negishi K, Madangopal R, Dong Y, Wolf ME, et al. (2025): Neurobiology of the incubation of drug craving: An update. Pharmacol Rev. 77:100022.

33. Chen Z, Chen W, Li Y, Moos M, Jr., Xiao D, Wang C (2022): Single-nucleus chromatin accessibility and RNA sequencing reveal impaired brain development in prenatally e-cigarette exposed neonatal rats. iScience. 25:104686.

34. Yan S, Li Q, Wang Y, Chen W, Chen Z, Zinsmaier AK, et al. (2026): Astrocytic D1 Dopamine-Signaling Regulates Synaptic Remodeling and Cocaine Seeking. bioRxiv.2026.2005. 2013.724947.

35. Hao Y, Stuart T, Kowalski MH, Choudhary S, Hoffman P, Hartman A, et al. (2024): Dictionary learning for integrative, multimodal and scalable single-cell analysis. Nat Biotechnol. 42:293–304.

36. Germain PL, Lun A, Garcia Meixide C, Macnair W, Robinson MD (2021): Doublet identification in single-cell sequencing data using scDblFinder. F1000Res. 10:979.

37. Krüger JM, Favaro PD, Liu M, Kitlińska A, Huang X, Raabe M, et al. (2013): Differential roles of postsynaptic density-93 isoforms in regulating synaptic transmission. Journal of Neuroscience. 33:15504–15517.

38. Wang YQ, Huang YH, Balakrishnan S, Liu L, Wang YT, Nestler EJ, et al. (2021): AMPA and NMDA Receptor Trafficking at Cocaine-Generated Synapses. J Neurosci. 41:1996–2011.

39. Jin L, Qi X, Liu J, Wright WJ, Schall TA, Li KL, et al. (2026): Refinement of Nucleus Accumbens Neuronal Dynamics during Cocaine Self-Administration Training. J Neurosci. 46.

40. He Y, Huang YH, Schluter OM, Dong Y (2023): Cue-versus reward-encoding basolateral amygdala projections to nucleus accumbens. Elife. 12.

41. He Y, Wang J, Li KL, Wang YQ, Freyberg Z, Dong Y (2023): Membrane excitability of nucleus accumbens neurons gates the incubation of cocaine craving. Neuropsychopharmacology. 48:1318–1327.

42. Graziane NM, Sun S, Wright WJ, Jang D, Liu Z, Huang YH, et al. (2016): Opposing mechanisms mediate morphine- and cocaine-induced generation of silent synapses. Nat Neurosci. 19:915–925.

43. Wang YQ, Huang YH, Balakrishnan S, Liu L, Wang YT, Nestler EJ, et al. (2021): AMPA and NMDA receptor trafficking at cocaine-generated synapses. Journal of Neuroscience. 41:1996–2011.

44. Yan S, Li Q, Wang Y, Chen W, Chen Z, Zinsmaier AK, et al. (2026): Dopamine signaling via astrocytic D1 receptors regulates nucleus accumbens synaptic remodeling and cocaine seeking. The Journal of Clinical Investigation.

45. Wang YQ, Wang J, Xia SH, Gutstein HB, Huang YH, Schluter OM, et al. (2021): Neuropathic pain generates silent synapses in thalamic projection to anterior cingulate cortex. Pain. 162:1322–1333.

46. Ma YY, Lee BR, Wang X, Guo C, Liu L, Cui R, et al. (2014): Bidirectional modulation of incubation of cocaine craving by silent synapse-based remodeling of prefrontal cortex to accumbens projections. Neuron. 83:1453–1467.

47. Ma YY, Wang X, Huang Y, Marie H, Nestler EJ, Schluter OM, et al. (2016): Re-silencing of silent synapses unmasks anti-relapse effects of environmental enrichment. Proc Natl Acad Sci U S A. 113:5089–5094.

48. Liao D, Hessler NA, Malinow R (1995): Activation of postsynaptically silent synapses during pairing-induced LTP in CA1 region of hippocampal slice. Nature. 375:400–404.

49. Holt LM, Minier-Toribio A, Futamura R, Browne CJ, Martínez-Rivera FJ, Markovic T, et al. (2025): Astrocytic CREB regulates transcriptomic, neuronal, and behavioral responses to cocaine. Science Advances. 11:eaea2419.

50. Tavakoli NS, Malone SG, Anderson TL, Neeley RE, Asadipooya A, Bardo MT, et al. (2024): Astrocyte Ca2+ in the dorsal striatum suppresses neuronal activity to oppose cue-induced reinstatement of cocaine seeking. Frontiers in Cellular Neuroscience. 18:1347491.

51. Ollivier M, Soto JS, Linker KE, Moye SL, Jami-Alahmadi Y, Jones AE, et al. (2024): Crym-positive striatal astrocytes gate perseverative behaviour. Nature. 627:358–366.

52. Kim J, Lee J, Song H, Koo JW, Kang S (2025): mGluR5 as a Potential Orchestrator of Astrocyte Interactions in Neurological Disorders. Neural Plast. 2025:7259018.

53. Badia-Soteras A, Mak A, Blok TM, Boers-Escuder C, van den Oever MC, Min R, et al. (2025): Astrocyte-Synapse Structural Plasticity in Neurodegenerative and Neuropsychiatric Diseases. Biol Psychiatry.

54. Kucukdereli H, Allen NJ, Lee AT, Feng A, Ozlu MI, Conatser LM, et al. (2011): Control of excitatory CNS synaptogenesis by astrocyte-secreted proteins Hevin and SPARC. Proc Natl Acad Sci U S A. 108:E440–449.

55. Shigetomi E, Bushong EA, Haustein MD, Tong X, Jackson-Weaver O, Kracun S, et al. (2013): Imaging calcium microdomains within entire astrocyte territories and endfeet with GCaMPs expressed using adeno-associated viruses. J Gen Physiol. 141:633–647.

56. Haustein MD, Kracun S, Lu XH, Shih T, Jackson-Weaver O, Tong X, et al. (2014): Conditions and constraints for astrocyte calcium signaling in the hippocampal mossy fiber pathway. Neuron. 82:413–429.

57. Isaac JT, Nicoll RA, Malenka RC (1995): Evidence for silent synapses: implications for the expression of LTP. Neuron. 15:427–434.

58. Huang X, Stodieck SK, Goetze B, Cui L, Wong MH, Wenzel C, et al. (2015): Progressive maturation of silent synapses governs the duration of a critical period. Proc Natl Acad Sci U S A. 112:E3131–3140.

59. Wright WJ, Dong Y (2021): Silent synapses in cocaine-associated memory and beyond. Journal of Neuroscience. 41:9275–9285.

60. Wright WJ, Dong Y (2020): Psychostimulant-Induced Adaptations in Nucleus Accumbens Glutamatergic Transmission. Cold Spring Harb Perspect Med. 10.

61. Yu X, Taylor AMW, Nagai J, Golshani P, Evans CJ, Coppola G, et al. (2018): Reducing Astrocyte Calcium Signaling In Vivo Alters Striatal Microcircuits and Causes Repetitive Behavior. Neuron. 99:1170–1187 e1179.

62. Yu X, Moye SL, Khakh BS (2021): Local and CNS-Wide Astrocyte Intracellular Calcium Signaling Attenuation In Vivo with CalEx(flox) Mice. J Neurosci. 41:4556–4574.

63. Viana JF, Dias JD, González-Arias C, Alves LS, Veiga A, Abreu DS, et al. (2025): Astrocytic mGluR5 signaling tunes emotional and cognitive processing in the adult brain. bioRxiv.2025.2007.2007.663457.

64. D’Ascenzo M, Fellin T, Terunuma M, Revilla-Sanchez R, Meaney DF, Auberson YP, et al. (2007): mGluR5 stimulates gliotransmission in the nucleus accumbens. Proc Natl Acad Sci U S A. 104:1995–2000.

65. Eroglu C, Allen NJ, Susman MW, O’Rourke NA, Park CY, Ozkan E, et al. (2009): Gabapentin receptor alpha2delta-1 is a neuronal thrombospondin receptor responsible for excitatory CNS synaptogenesis. Cell. 139:380–392.

66. Risher WC, Kim N, Koh S, Choi JE, Mitev P, Spence EF, et al. (2018): Thrombospondin receptor alpha2delta-1 promotes synaptogenesis and spinogenesis via postsynaptic Rac1. J Cell Biol. 217:3747–3765.

67. Singh SK, Stogsdill JA, Pulimood NS, Dingsdale H, Kim YH, Pilaz LJ, et al. (2016): Astrocytes Assemble Thalamocortical Synapses by Bridging NRX1alpha and NL1 via Hevin. Cell. 164:183–196.

68. Henneberger C, Papouin T, Oliet SH, Rusakov DA (2010): Long-term potentiation depends on release of D-serine from astrocytes. Nature. 463:232–236.

69. Higashimori H, Morel L, Huth J, Lindemann L, Dulla C, Taylor A, et al. (2013): Astroglial FMRP-dependent translational down-regulation of mGluR5 underlies glutamate transporter GLT1 dysregulation in the fragile X mouse. Hum Mol Genet. 22:2041–2054.

70. Morel L, Higashimori H, Tolman M, Yang Y (2014): VGluT1+ neuronal glutamatergic signaling regulates postnatal developmental maturation of cortical protoplasmic astroglia. J Neurosci. 34:10950–10962.

71. Lamprecht R (2026): The role of astrocytic ephrins and Eph receptors in astrocyte function, synaptic plasticity, and memory formation. Neurosci Biobehav Rev. 183:106552.

72. Koeppen J, Nguyen AQ, Nikolakopoulou AM, Garcia M, Hanna S, Woodruff S, et al. (2018): Functional Consequences of Synapse Remodeling Following Astrocyte-Specific Regulation of Ephrin-B1 in the Adult Hippocampus. J Neurosci. 38:5710–5726.

73. Bacon C, Endris V, Rappold GA (2013): The cellular function of srGAP3 and its role in neuronal morphogenesis. Mech Dev. 130:391–395.

74. Carlson BR, Lloyd KE, Kruszewski A, Kim IH, Rodriguiz RM, Heindel C, et al. (2011): WRP/srGAP3 facilitates the initiation of spine development by an inverse F-BAR domain, and its loss impairs long-term memory. J Neurosci. 31:2447–2460.

75. Bernardinelli Y, Randall J, Janett E, Nikonenko I, Konig S, Jones EV, et al. (2014): Activity-dependent structural plasticity of perisynaptic astrocytic domains promotes excitatory synapse stability. Curr Biol. 24:1679–1688.

76. Lavialle M, Aumann G, Anlauf E, Prols F, Arpin M, Derouiche A (2011): Structural plasticity of perisynaptic astrocyte processes involves ezrin and metabotropic glutamate receptors. Proc Natl Acad Sci U S A. 108:12915–12919.

77. Siemsen BM, McFaddin JA, Haigh K, Brock AG, Nan Leath M, Hooker KN, et al. (2020): Amperometric measurements of cocaine cue and novel context-evoked glutamate and nitric oxide release in the nucleus accumbens core. J Neurochem. 153:599–616.

78. Scheyer AF, Christian DT, Wolf ME, Tseng KY (2018): Emergence of Endocytosis-Dependent mGlu1 LTD at Nucleus Accumbens Synapses After Withdrawal From Cocaine Self-Administration. Front Synaptic Neurosci. 10:36.

79. Snyder EM, Philpot BD, Huber KM, Dong X, Fallon JR, Bear MF (2001): Internalization of ionotropic glutamate receptors in response to mGluR activation. Nat Neurosci. 4:1079–1085.

80. Lee S, Kim J, Ryu HH, Jang H, Lee D, Lee S, et al. (2024): SHP2 regulates GluA2 tyrosine phosphorylation required for AMPA receptor endocytosis and mGluR-LTD. Proc Natl Acad Sci U S A. 121:e2316819121.

81. Fan S, Gangwar SP, Machius M, Rudenko G (2021): Interplay between hevin, SPARC, and MDGAs: Modulators of neurexin-neuroligin transsynaptic bridges. Structure. 29:664–678 e666.

82. Schmidt HD, Schassburger RL, Guercio LA, Pierce RC (2013): Stimulation of mGluR5 in the accumbens shell promotes cocaine seeking by activating PKC gamma. J Neurosci. 33:14160–14169.

83. Novak M, Halbout B, O’Connor EC, Rodriguez Parkitna J, Su T, Chai M, et al. (2010): Incentive learning underlying cocaine-seeking requires mGluR5 receptors located on dopamine D1 receptor-expressing neurons. J Neurosci. 30:11973–11982.

84. Huang CC, Liang YC, Lee CC, Hsu KS (2015): Cocaine Withdrawal Impairs mGluR5-Dependent Long-Term Depression in Nucleus Accumbens Shell Neurons of Both Direct and Indirect Pathways. Mol Neurobiol. 52:1223–1233.

85. Knackstedt LA, Moussawi K, Lalumiere R, Schwendt M, Klugmann M, Kalivas PW (2010): Extinction training after cocaine self-administration induces glutamatergic plasticity to inhibit cocaine seeking. J Neurosci. 30:7984–7992.

86. Kalivas PW (2009): The glutamate homeostasis hypothesis of addiction. Nat Rev Neurosci. 10:561–572.

87. Wolf ME (1998): The role of excitatory amino acids in behavioral sensitization to psychomotor stimulants. Progress in neurobiology. 54:679–720.

88. Knackstedt LA, Melendez RI, Kalivas PW (2010): Ceftriaxone restores glutamate homeostasis and prevents relapse to cocaine seeking. Biol Psychiatry. 67:81–84.

89. Reissner KJ, Gipson CD, Tran PK, Knackstedt LA, Scofield MD, Kalivas PW (2015): Glutamate transporter GLT-1 mediates N-acetylcysteine inhibition of cocaine reinstatement. Addict Biol. 20:316–323.

90. Shen HW, Scofield MD, Boger H, Hensley M, Kalivas PW (2014): Synaptic glutamate spillover due to impaired glutamate uptake mediates heroin relapse. J Neurosci. 34:5649–5657.

